# Time-resolved Luminal Cross-Sectional Area Waveform Reconstruction in Arteries and Veins using Physics-Informed Neural Networks: From In-Silico Benchmarks to In-Vivo Echo-Doppler Data

**DOI:** 10.64898/2026.12.01.770424

**Authors:** Javier Orera, Yago Estévez, Luis Sánchez-Fuster, Jordi Alastruey, Esteban Calvo, Abraham Prieto, Javier Murillo

## Abstract

Patient-specific cardiovascular models require parameters that are difficult to measure, such as the lumen geometry and the wall stiffness. Magnetic Resonance Imaging (MRI) and Echo-Doppler ultrasound provide the velocity waveform along the vessel, but the lumen area is obtained by segmenting the vessel wall in the images, a process that depends on the device, the algorithm and the operator, and for which no ground truth is usually available. In this work we combine the one-dimensional (1D) equations of blood flow in compliant vessels with Physics-Informed Neural Networks (PINNs) to reconstruct the time-resolved lumen area waveform from the velocity and a single peak-systolic area value per section, using mass conservation only and without pressure data or boundary conditions. In-silico tests in a thoracic aorta, including localised stiffening, aneurysmal dilations, noise and sparse sampling, give area errors below 4%. The method is then applied to in-vivo MRI data of the descending aorta and to Echo-Doppler data of the left common carotid artery, where, trained at only three sections, the PINN reproduces the area segmented from B-mode images at 13 sections with a mean error of 2.3%. Finally, the approach is extended to veins with an in-silico dataset of the common femoral vein, generated with a calibrated venous tube law, where the area is reconstructed from two measurement locations with a mean error of 4.4%, decreasing to 2.3% when 47 sections are used. Since the reconstructed area is, by construction, consistent with mass conservation and the measured flow, its comparison with the segmented area provides a physics-based check of MRI and Echo-Doppler measurements in arteries and veins, identifying the sections whose area, velocity or synchronisation should be reviewed.

## 1. Introduction

State-of-the-art cardiovascular simulators are fast thanks to increasing computing resources and advances in numerical schemes [1], but they require parameters that are non-measurable or difficult to estimate. Three-dimensional (3D) simulations offer detailed insight into local haemodynamics but are limited in spatial scope and computational cost. One-dimensional (1D) models, instead, capture the essential wave dynamics of blood flow across entire arterial and venous networks at a reasonable cost, and can be coupled with whole-body boundary conditions to explore phenomena such as postural haemodynamic shifts or cerebral autoregulation [2, 1].

Deploying these models in practice raises a fundamental bottleneck: signal and parameter inference. Critical parameters, such as the wall stiffness, commonly expressed through the Pulse Wave Velocity (PWV), and the lumen geometry, are often unknown or poorly measured, and clinical data are typically sparse, noisy and constrained by device limitations, which leads to a severely underdetermined inverse problem. Empirical estimates such as the Time-to-Foot (TTF) [3] or the carotid-femoral PWV (cfPWV) [4] provide coarse values, but cannot capture spatial or temporal variability. The problem is even harder in veins, whose walls are highly compliant and collapsible and whose mechanical properties are rarely known [2].

In clinical practice, the haemodynamic information along a vessel comes usually from MRI [5] and Echo-Doppler ultrasound. Both provide the velocity waveform at several sections, but the lumen area is not measured directly: it is obtained by segmenting the vessel wall in the images, either in the MRI angiography, often only at a single instant of the cardiac cycle, or frame by frame in the B-mode ultrasound sequence. The resulting area depends on the device, the image resolution, the segmentation algorithm and the operator. In ultrasound, the pressure of the probe can compress the vessel, the insonation angle biases the velocity, breathing and out-of-plane motion change the imaged section, and the sections are usually recorded in successive acquisitions, that is, in different cardiac cycles. Pressure is rarely available, or only at a single location [3]. None of these data provide the full spatio-temporal field required for direct modelling, and there is usually no ground truth against which the segmented area can be checked before it is used to estimate vascular parameters or as input to patient-specific models.

The present study addresses both problems with Physics-Informed Neural Networks (PINNs) [6], which embed mass and momentum conservation and the constitutive law of the vessel wall in the loss function, so that hidden physiological variables can be inferred from sparse measurements consistently with the known dynamics. Because the velocity and the area along a vessel are not independent, but are linked by mass conservation, a PINN can reconstruct from the measured velocity an area waveform that is physically consistent with it, and the comparison between this waveform and the area segmented by the device gives a physics-based measure of the consistency of the measurement.

PINNs constrained by 1D blood flow models were first applied to clinical data by Kissas et al. [7], who inferred arterial pressure from 4D-flow MRI measurements in the aorta/carotid bifurcation of a healthy volunteer. In that work, the network is trained with the full velocity and area waveforms over the cardiac cycle at the measured sections, while the wall stiffness, obtained from an empirical relation, the reference area and the external pressure are prescribed from literature values; the pressure is therefore largely determined by the assumed tube law, and in the in-vivo case it is only compared with a physiological range rather than with a pressure measurement. Here we address a different and less constrained problem: we reconstruct the full time-resolved lumen area from the velocity and a single area value per section, using mass conservation alone, without a tube law, an assumed wall stiffness or PWV, or boundary conditions, and we validate the reconstruction directly against in-vivo MRI and Echo-Doppler area measurements.

We propose a PINN framework and test it with in-silico and in-vivo data in the thoracic aorta, including the ascending aorta (AA), the supra-aortic branches, namely the brachiocephalic artery (BCA), the left common carotid artery (LCCA) and the left subclavian artery (LSA), the descending aorta (DA) as well as in the left common femoral vein (LCFV). From the velocity waveform and the lumen area measured only at peak systole, and using mass conservation only, we reconstruct the full space-time evolution of the cross-sectional area, recovering the diastolic geometry despite the missing diastolic information and without pressure data or boundary conditions. The method is assessed first with in-silico data, including noise, sparse sampling and pathological changes in the geometry and stiffness, and then with in-vivo MRI data of the DA and in-vivo Echo-Doppler data of the LCCA. In the latter, the network is trained with the velocity and a single systolic area value at only three sections, and the reconstruction is compared with the area segmented from the B-mode images at 13 sections, which tests both the reconstruction and the physical consistency of the segmented signal. For a vein such as the LCFV, whose wall mechanics differ from those of arteries, the flow-rate waveforms and the maximum lumen area measured only at the inlet and outlet sections are used to reconstruct the time-resolved lumen area at any intermediate section, using the same mass-conservation approach. This strategy shows how physics-informed models can recover clinically meaningful vascular information from incomplete clinical data and assess its physical consistency, without full-field measurements or the specification of boundary conditions, and it is proposed as a tool to check the area segmented by MRI and Echo-Doppler devices.

## 2. Methods

### 2.1. 1D mathematical modeling of elastic vessels

One-dimensional (1D) blood flow models are widely used to capture the dynamics of pressure and velocity waves in deformable vessels with notable precision. These models are governed by a coupled system of partial differential equations (PDEs) that reflect the principles of mass and momentum conservation. The variables used in these equations have been non-dimensionalized to enhance the performance and stability of the PINN. A comprehensive description of the non-dimensionalization process can be found in [8]. The mass and momentum conservation equations read:

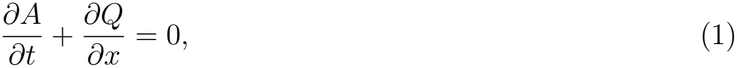

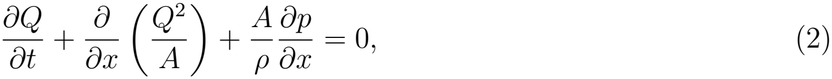

where *x* is the axial coordinate along the vessel, *t* is time, *A*(*x, t*) is the cross-sectional area of the lumen, *Q*(*x, t*) = *A*(*x, t*) *u*(*x, t*) is the volume flow rate, with *u*(*x, t*) the cross-sectionally averaged axial velocity, *p*(*x, t*) is the average internal pressure over the cross section, and *ρ* denotes the blood density. Viscous friction between the blood and the vessel wall, i.e. the effect of the wall shear stress, is neglected in this study, and we consider that pressure reference gradients are spatially uniform (*∂p*_*o*_ = *∂p*_*e*_ = 0). The details of the numerical solver can be found in [1].

To fully specify the system of equations, a constitutive relation, commonly referred to as a *tube law*, is required to relate the pressure *p* to the cross-sectional area *A*. This relationship captures the fluid–structure interaction inherent in blood flow through compliant vessels. It is expressed in terms of the transmural pressure *p*_*tr*_, defined as the difference between the internal pressure *p* and the external pressure *p*_*e*_:

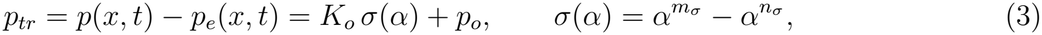

where *α* = *A*/*A*_*o*_ is the normalized cross-sectional area, *A*_*o*_(*x*) is the reference area, *K*_*o*_(*x*) represents the vessel stiffness, and *p*_*o*_(*x*) is a reference pressure. The nonlinear function *σ*(*α*) governs the wall’s elastic response, with exponents *m*_*σ*_ and *n*_*σ*_ depending on the vessel type. For arteries, standard choices are *m*_*σ*_ = 1/2 and *n*_*σ*_ = 0, whereas for veins typical values are *m*_*σ*_ = 10 and *n*_*σ*_ = − 3/2 [2]; in Test case D, *m*_*σ*_ and *K*_*o*_ are calibrated for the LCFV (Section 3.4). The stiffness is related to the pulse wave velocity (PWV) through the wave speed of the system, 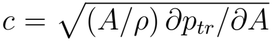, which, evaluated at the reference state (*α* = 1), gives

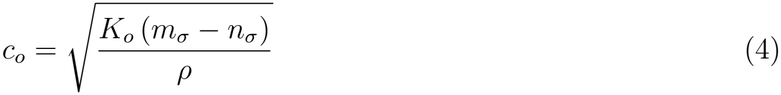

where *c*_*o*_ is the PWV at the reference area. For arteries (*m*_*σ*_ = 1/2, *n*_*σ*_ = 0), this reduces to 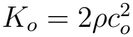.

### 2.2 1D PINN models of elastic vessels

Physics-Informed Neural Networks (PINNs) integrate neural network architectures with physical laws, expressed through PDE residuals [6]. Instead of learning only from data, PINNs also minimize the residuals of governing equations by embedding them directly into the loss function. This allows for the model to respect the fundamental conservation principles. Additional constraints—such as those from constitutive laws, geometric symmetry, or periodicity—can be seamlessly incorporated into the training pipeline as additional loss terms. Moreover, any supplementary physical measurements or prior knowledge can be fused with the defined training objectives to enforce physics-consistent learning. For a detailed explanation of PINNs in haemodynamics, see [8, 9].

In general, the loss function *ℒ* (***w***) to be minimized during training of the PINN is built as the addition of different loss components as:

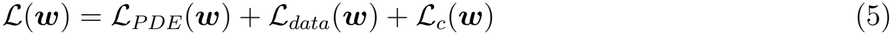

with ***w*** the parameters (weights and biases) of the neural network, *ℒ*_*PDE*_ the loss associated with the Partial Differential Equations (PDEs) that describe the physics of the problem, the *ℒ*_*data*_ loss associated with the fitting of the available data and *ℒ*_*c*_ the loss associated with the different constrains, such as boundary conditions, periodicity, etc.

#### 2.2.1. Lumen area inverse reconstruction

We train a *PℐNN*_*mass*_ model for each vessel in the thoracic network to reconstruct *A*(*x, t*) based solely on the PDE governing mass conservation. The loss function for *PℐNN*_*mass*_ is defined as:

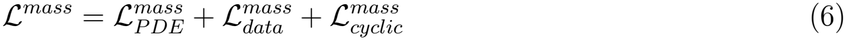

The PDE loss term 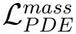 is given by:

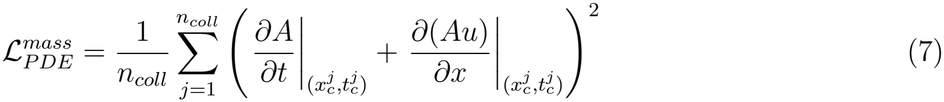

where *A*(*x, t*) and *u*(*x, t*) are the lumen area and the cross-sectionally averaged velocity predicted by the neural network PINN_*mass*_, which takes the position *x* and time *t* as inputs and has trainable parameters ***w***_*mass*_, i.e. (*A, u*) = PINN_*mass*_(*x, t*; ***w***_*mass*_). The residual is evaluated at *n*_*coll*_ collocation points 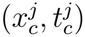 randomly sampled over the space–time domain {*x* ∈ [*x*_*o*_, *x*_*f*_ ], *t* ∈ [*t*_*o*_, *T* ]}, where no data are required. Here, *x*_*o*_ and *x*_*f*_ refer to the initial and terminal spatial locations of the vessel, hence *L* = *x*_*f*_ − *x*_*o*_ is the length of the vessel, *t*_*o*_ is the start of the cardiac cycle, and *T* is the period of the cardiac cycle.

The data loss 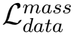 and the cyclic loss 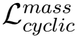 are defined as:

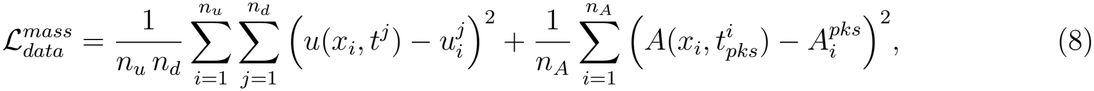

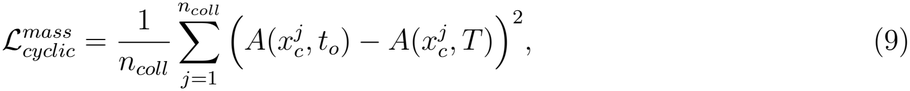

where *n*_*u*_ is the number of sections *x*_*i*_ where the velocity waveform is measured, *n*_*d*_ is the number of time samples per cardiac cycle at each of these sections, *t*^*j*^ (*j* = 1, … , *n*_*d*_) are the sampling instants, and 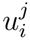 is the measured velocity at section *x*_*i*_ and time *t*^*j*^. The second term uses the area: *n*_*A*_ is the number of sections where the area is measured, 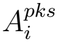 is the measured peak-systolic area at section *x*_*i*_, and 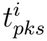 is the time instant at which the area waveform reaches its peak at that section. Therefore, only one area value per section is used for training. If the section-specific peak time 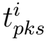 is not available and only a length-averaged systolic peak time *t*_*sys*_ can be determined, the same instant is used for all sections, i.e. 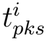 is replaced by *t*_*sys*_ in Eq. (8) and the predicted area *A*(*x*_*i*_, *t*_*sys*_) is compared with 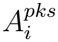. The cyclic loss enforces the periodicity of the cardiac cycle, which is especially important to reconstruct the lumen area, given the limited data available within the domain and the absence of boundary conditions. A schematic of the training setup for PINN_*mass*_ is shown in Figure 1.

**Figure 1.**
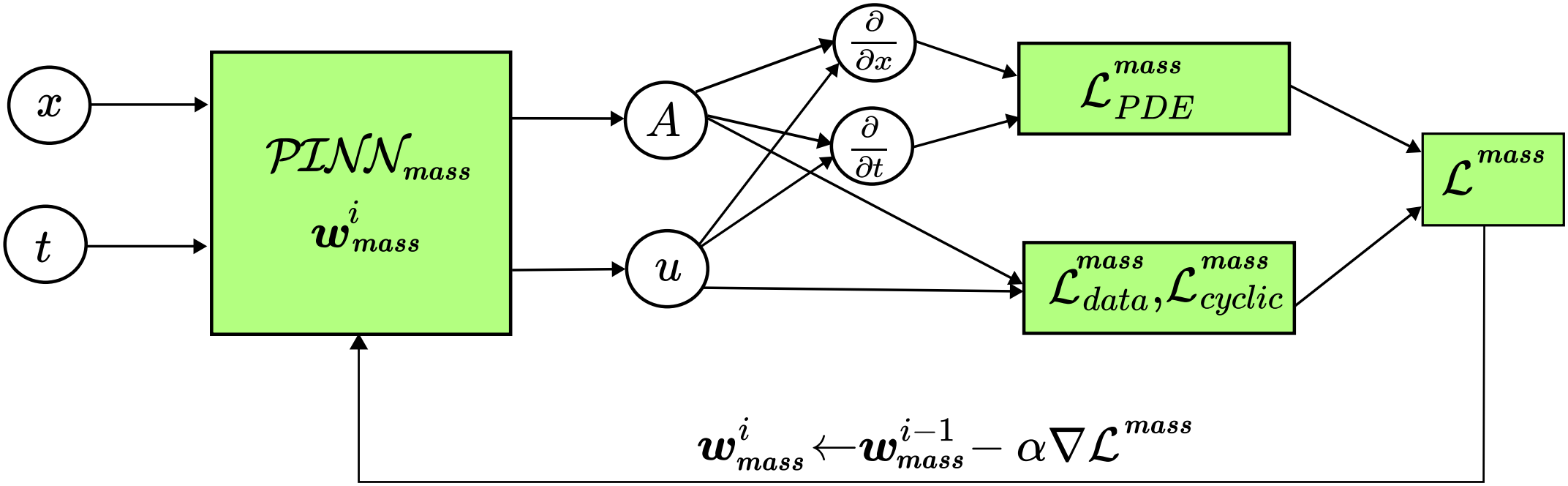
Test case A. Scheme of a PINN using the mass conservation PDE equation to estimate lumen area using the available data.

## 3 Test cases and results

This work first focuses on the thoracic aortic network, a critical set of large compliant arteries that serves as the primary conduit between the heart’s output and the distribution of blood to the brain, upper limbs, abdomen and lower limbs. Then, the flow in the left common carotid artery is studied, followed by the left common femoral vein.

In this study, four distinct test cases with their corresponding sub-cases are studied.

In Test case A, we used in-silico data by running a one-dimensional (1D) Finite Volume (FV) solver on a real patient’s thoracic aortic network geometry. In-silico flow and pressure data are generated by running the 1D FV numerical scheme using the vascular geometry measured in [3]. The objective of the PINN algorithm is to reconstruct the diastolic value of the area of the arteries in the thoracic aorta as well as its evolution, using only in-silico velocity data and the value of the lumen area at peak-systolic time. This choice of training data reproduces the clinical acquisition strategy in [5]: ECG-gated phase-contrast MRI provides the velocity waveform densely along the aorta, whereas the lumen area is usually available only at one instant of the cardiac cycle, close to peak systole, from angiography. The performance of the algorithm was also studied in the presence of descending aortic dilations, clinically known as aneurysms. Results of the implemented PINN algorithms are compared against in-silico data in this test case.

In Test case B, instead of using in-silico data, we train the algorithm with in-vivo data from the same patient of Test case A. Again, the PINN algorithm aims to reconstruct the value of the lumen area in the thoracic aorta, as well as its temporal evolution. We compare the in-vivo measurements of the diastolic lumen area in the thoracic aorta with the PINN reconstruction.

In Test case C, we use in-vivo Echo-Doppler ultrasound data of the left common carotid artery of a healthy 28-year-old male, recorded at 13 sections along the vessel. The velocity waveform is extracted from the Doppler spectrum and the lumen area from an automatic segmentation of the arterial walls in the B-mode images. The PINN is trained with the velocity and a single systolic area value at only three sections, and the reconstructed area is compared with the area segmented at all 13 sections. Since the reconstruction is consistent with mass conservation and the measured flow, this comparison provides a check of the physical consistency of the segmented area signal.

In Test case D, the method is applied to the left common femoral vein of a healthy 26-year-old male. Since no in-vivo area measurements are available for this vein, the reference data are the flow rate waveform at inlet and outlet sections, *D*_*Q*_, presented in and computed in [10], using a 1D model of the venous network of the leg, built from Echo-Doppler measurements of the same subject. The area is then reconstructed, as in the arterial test cases, from the flow and a single peak-systolic area value per section using mass conservation only, first with data at the 2 reference inlet and outlet locations and then at 3, 5 and 47 sections, to assess the effect of the number of measurement locations.

Table 1 shows a summary of the different test cases and sub-cases, as well as the training and validation/comparison datasets (in-silico, in-vivo or reference) employed to feed the algorithms.

**Table 1:**
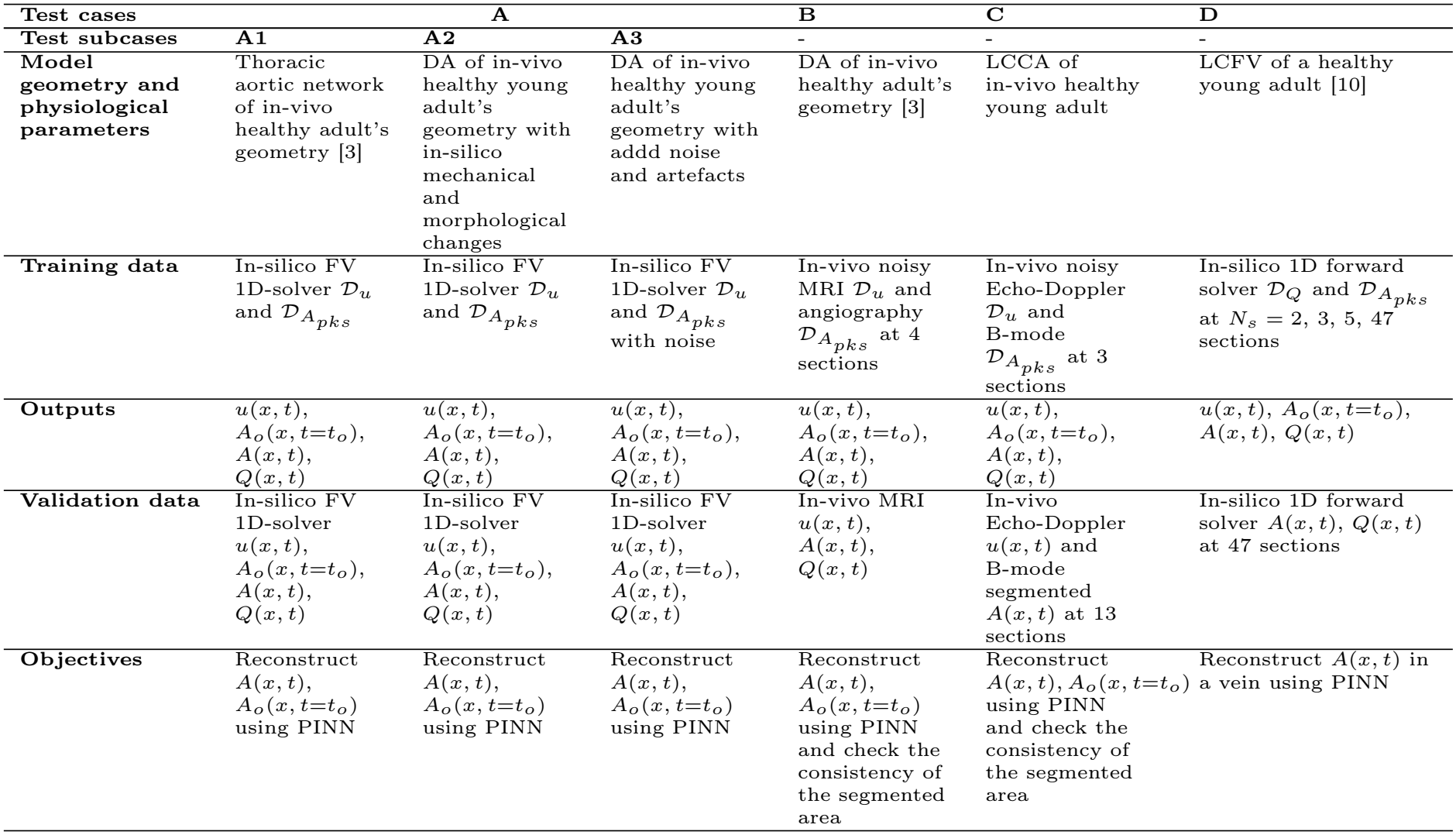
Summary of test cases A, B, C and D studied. DA: descending aorta; LCCA: left common carotid artery; LCFV: left common femoral vein.

| **Test cases** | **A** |  |  | **B** | **C** | **D** |
| **Test subcases** | **A1** | **A2** | **A3** | - | - | - |
|---|---|---|---|---|---|---|
| **Model geometry and physiological parameters** | Thoracic aortic network of in-vivo healthy adult's geometry [3] | DA of in-vivo healthy young adult's geometry with in-silico mechanical and morphological changes | DA of in-vivo healthy young adult's geometry with addd noise and artefacts | DA of in-vivo healthy adult's geometry [3] | LCCA of in-vivo healthy young adult | LCFV of a healthy young adult [10] |
| **Training data** | In-silico FV 1D-solver 𝒟<sub>*u*</sub> and 𝒟<sub>*A*<sub>*pks*</sub></sub> | In-silico FV 1D-solver 𝒟<sub>*u*</sub> and 𝒟<sub>*A*<sub>*pks*</sub></sub> | In-silico FV 1D-solver 𝒟<sub>*u*</sub> and 𝒟<sub>*A*<sub>*pks*</sub></sub> with noise | In-vivo noisy MRI 𝒟<sub>*u*</sub> and angiography 𝒟<sub>*A*<sub>*pks*</sub></sub> at 4 sections | In-vivo noisy Echo-Doppler 𝒟<sub>*u*</sub> and B-mode 𝒟<sub>*A*<sub>*pks*</sub></sub> at 3 sections | In-silico 1D forward solver 𝒟<sub>*Q*</sub> and 𝒟<sub>*A*<sub>*pks*</sub></sub> at *N*<sub>*s*</sub> = 2, 3, 5, 47 sections |
| **Outputs** | *u*(*x*, *t*), *A*<sub>*o*</sub>(*x*, *t*=*t*<sub>*o*</sub>), *A*(*x*, *t*), *Q*(*x*, *t*) | *u*(*x*, *t*), *A*<sub>*o*</sub>(*x*, *t*=*t*<sub>*o*</sub>), *A*(*x*, *t*), *Q*(*x*, *t*) | *u*(*x*, *t*), *A*<sub>*o*</sub>(*x*, *t*=*t*<sub>*o*</sub>), *A*(*x*, *t*), *Q*(*x*, *t*) | *u*(*x*, *t*), *A*<sub>*o*</sub>(*x*, *t*=*t*<sub>*o*</sub>), *A*(*x*, *t*), *Q*(*x*, *t*) | *u*(*x*, *t*), *A*<sub>*o*</sub>(*x*, *t*=*t*<sub>*o*</sub>), *A*(*x*, *t*), *Q*(*x*, *t*) | *u*(*x*, *t*), *A*<sub>*o*</sub>(*x*, *t*=*t*<sub>*o*</sub>), *A*(*x*, *t*), *Q*(*x*, *t*) |
| **Validation data** | In-silico FV 1D-solver *u*(*x*, *t*), *A*<sub>*o*</sub>(*x*, *t*=*t*<sub>*o*</sub>), *A*(*x*, *t*), *Q*(*x*, *t*) | In-silico FV 1D-solver *u*(*x*, *t*), *A*<sub>*o*</sub>(*x*, *t*=*t*<sub>*o*</sub>), *A*(*x*, *t*), *Q*(*x*, *t*) | In-silico FV 1D-solver *u*(*x*, *t*), *A*<sub>*o*</sub>(*x*, *t*=*t*<sub>*o*</sub>), *A*(*x*, *t*), *Q*(*x*, *t*) | In-vivo MRI *u*(*x*, *t*), *A*(*x*, *t*), *Q*(*x*, *t*) | In-vivo Echo-Doppler *u*(*x*, *t*) and B-mode segmented *A*(*x*, *t*) at 13 sections | In-silico 1D forward solver *A*(*x*, *t*), *Q*(*x*, *t*) at 47 sections |
| **Objectives** | Reconstruct *A*(*x*, *t*), *A*<sub>*o*</sub>(*x*, *t*=*t*<sub>*o*</sub>) using PINN | Reconstruct *A*(*x*, *t*), *A*<sub>*o*</sub>(*x*, *t*=*t*<sub>*o*</sub>) using PINN | Reconstruct *A*(*x*, *t*), *A*<sub>*o*</sub>(*x*, *t*=*t*<sub>*o*</sub>) using PINN | Reconstruct *A*(*x*, *t*), *A*<sub>*o*</sub>(*x*, *t*=*t*<sub>*o*</sub>) using PINN and check the consistency of the segmented area | Reconstruct *A*(*x*, *t*), *A*<sub>*o*</sub>(*x*, *t*=*t*<sub>*o*</sub>) using PINN and check the consistency of the segmented area | Reconstruct *A*(*x*, *t*) in a vein using PINN |

### 3.1 Test case A: In-silico data of a healthy adult thoracic aorta

In [3], measurements were conducted on the thoracic aorta of a healthy adult. Phase-contrast MRI (PC-MRI) combined with flash angiography was employed to record blood flow at various locations along the thoracic aorta. Simultaneously, applanation tonometry (using the SphygmoCor system) was used to measure pressure at the left common carotid artery (LCCA). After data acquisition, the geometry of the arterial network was segmented. Measurements are performed along the length of each segment as well as the radius at both the proximal and distal ends. To generate the in-silico data, the 1D FV solver requires the wall elasticity, which is prescribed through the reference PWV. Following [3], a uniform value *PWV* = 4.56 m/s is used for all the arteries of the network; this value was obtained in [3] with the foot-to-foot method, from the transit time of the PC-MRI flow waveforms between the ascending aorta and the distal descending aorta of this subject. Note that the wall elasticity is not reconstructed by the PINN in this work: PINN_*mass*_ only uses the mass conservation equation, which does not involve the tube law, so the lumen area is reconstructed without any assumption on the wall stiffness. The value of PWV is only needed to generate the in-silico reference data.

In this work, we consider 27 cross-sections along the thoracic aortic network (*x*_1_ to *x*_27_), where in-silico training and test data (velocity and peak-systolic area) is available. Table 2 shows the locations of these cross-sections. In the figures for the subsequent test cases A1, A2 and A3, only the data at the blue-highlighted coordinates are used for error assessment and to visualize the PINN reconstruction against the reference in-silico predictions from the 1D-FV solver. Diastolic radii are only used for validation, not for training.

**Table 2:** Axial coordinate grid (left) and diastolic radii (right), with the global parameters at the bottom, for the different arteries of the thoracic aortic network. Coordinates in blue are used for visualization and validation purposes in Test case A1. AA: ascending aorta; BCA: brachiocephalic artery; LCCA: left common carotid artery; LSA: left subclavian artery; DA: descending aorta.

|  | AA | BCA | LCCA | LSA | DA |  | AA | BCA | LCCA | LSA | DA |
|---|---|---|---|---|---|---|---|---|---|---|---|
| **Axis coordinate (cm)** |  |  |  |  |  | **Diastolic radius (cm) – only used for validation** |  |  |  |  |  |
| *x*<sub>1</sub> | 0.00 | 0.00 | 0.00 | 0.00 | 0.00 | *r*<sub>1</sub> | 1.24 | 0.70 | 0.51 | 0.53 | 1.09 |
| *x*<sub>2</sub> | 0.97 | 1.00 | 1.00 | 1.00 | 0.76 | *r*<sub>2</sub> | 1.28 | 0.575 | 0.41 | 0.44 | 1.08 |
| *x*<sub>3</sub> | 1.94 | 2.00 | 2.00 | 2.00 | 1.52 | *r*<sub>3</sub> | 1.32 | 0.45 | 0.31 | 0.35 | 1.075 |
| *x*<sub>4</sub> | 2.97 | 3.10 | 2.615 | 2.655 | 2.55 | *r*<sub>4</sub> | 1.32 | 0.44 | 0.30 | 0.35 | 1.07 |
| *x*<sub>5</sub> | 4.00 | 4.20 | 3.23 | 3.31 | 3.58 | *r*<sub>5</sub> | 1.32 | 0.43 | 0.29 | 0.35 | 1.06 |
| *x*<sub>6</sub> | 5.00 | – | – | – | 4.55 | *r*<sub>6</sub> | 1.32 | – | – | – | 1.03 |
| *x*<sub>7</sub> | 6.00 | – | – | – | 5.52 | *r*<sub>7</sub> | 1.28 | – | – | – | 1.00 |
| *x*<sub>8</sub> | 6.29 | – | – | – | 6.52 | *r*<sub>8</sub> | 1.255 | – | – | – | 0.965 |
| *x*<sub>9</sub> | 6.58 | – | – | – | 7.52 | *r*<sub>9</sub> | 1.23 | – | – | – | 0.93 |
| *x*<sub>10</sub> | – | – | – | – | 8.505 | *r*<sub>10</sub> | 1.23 | – | – | – | 0.92 |
| *x*<sub>11</sub> | – | – | – | – | 9.49 | *r*<sub>11</sub> | 1.23 | – | – | – | 0.91 |
| *x*<sub>12</sub> | – | – | – | – | 10.505 | *r*<sub>12</sub> | 1.23 | – | – | – | 0.895 |
| *x*<sub>13</sub> | – | – | – | – | 11.52 | *r*<sub>13</sub> | 1.23 | – | – | – | 0.88 |
| *x*<sub>14</sub> | – | – | – | – | 12.52 | *r*<sub>14</sub> | 1.23 | – | – | – | 0.87 |
| *x*<sub>15</sub> | – | – | – | – | 13.52 | *r*<sub>15</sub> | 1.23 | – | – | – | 0.86 |
| *x*<sub>16</sub> | – | – | – | – | 14.52 | *r*<sub>16</sub> | 1.23 | – | – | – | 0.855 |
| *x*<sub>17</sub> | – | – | – | – | 15.52 | *r*<sub>17</sub> | – | – | – | – | 0.85 |
| *x*<sub>18</sub> | – | – | – | – | 16.07 | *r*<sub>18</sub> | – | – | – | – | 0.84 |
| *x*<sub>19</sub> | – | – | – | – | 16.62 | *r*<sub>19</sub> | – | – | – | – | 0.83 |
| *x*<sub>20</sub> | – | – | – | – | 18.07 | *r*<sub>20</sub> | – | – | – | – | 0.805 |
| *x*<sub>21</sub> | – | – | – | – | 19.52 | *r*<sub>21</sub> | – | – | – | – | 0.78 |
| *x*<sub>22</sub> | – | – | – | – | 20.725 | *r*<sub>22</sub> | – | – | – | – | 0.765 |
| *x*<sub>23</sub> | – | – | – | – | 21.93 | *r*<sub>23</sub> | – | – | – | – | 0.75 |
| *x*<sub>24</sub> | – | – | – | – | 22.725 | *r*<sub>24</sub> | – | – | – | – | 0.75 |
| *x*<sub>25</sub> | – | – | – | – | 23.52 | *r*<sub>25</sub> | – | – | – | – | 0.75 |
| *x*<sub>26</sub> | – | – | – | – | 24.3 | *r*<sub>26</sub> | – | – | – | – | 0.75 |
| *x*<sub>27</sub> | – | – | – | – | 25.08 | *r*<sub>27</sub> | – | – | – | – | 0.75 |
| *c<sub>o</sub>* (m/s) | 4.56 | 4.56 | 4.56 | 4.56 | 4.56 |  |  |  |  |  |  |
| *L* (cm) | 6.58 | 4.20 | 3.23 | 3.31 | 25.08 |  |  |  |  |  |  |
| *T* (s) | 1.0150 | 1.0150 | 1.0150 | 1.0150 | 1.0150 |  |  |  |  |  |  |

Figure 2 shows the thoracic aortic network as well as the spatial distribution of available area and velocity measurements across the thoracic aortic network, including the AA, aortic arch branches, and DA. This sampling configuration is consistent with the acquisition strategy presented in [5], where densely sampled MRI velocity profiles were captured along the aorta, while area measurements were available only at the cardiac cycle time instant when the waveform at a specific location *i* of the artery reaches its peak value during systole, that is, 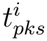. As depicted in Figure 2, the main arteries included in the thoracic aortic network are: thoracic aortic network (Ascending Aorta (AA), Aortic Arch (AArch), Descending Aorta (DA), and the three upper cerebral branches: Brachiocephalic Artery (BCA), Left Common Carotid Artery (LCCA) and Left Subclavian Artery (LSA).

**Figure 2.**
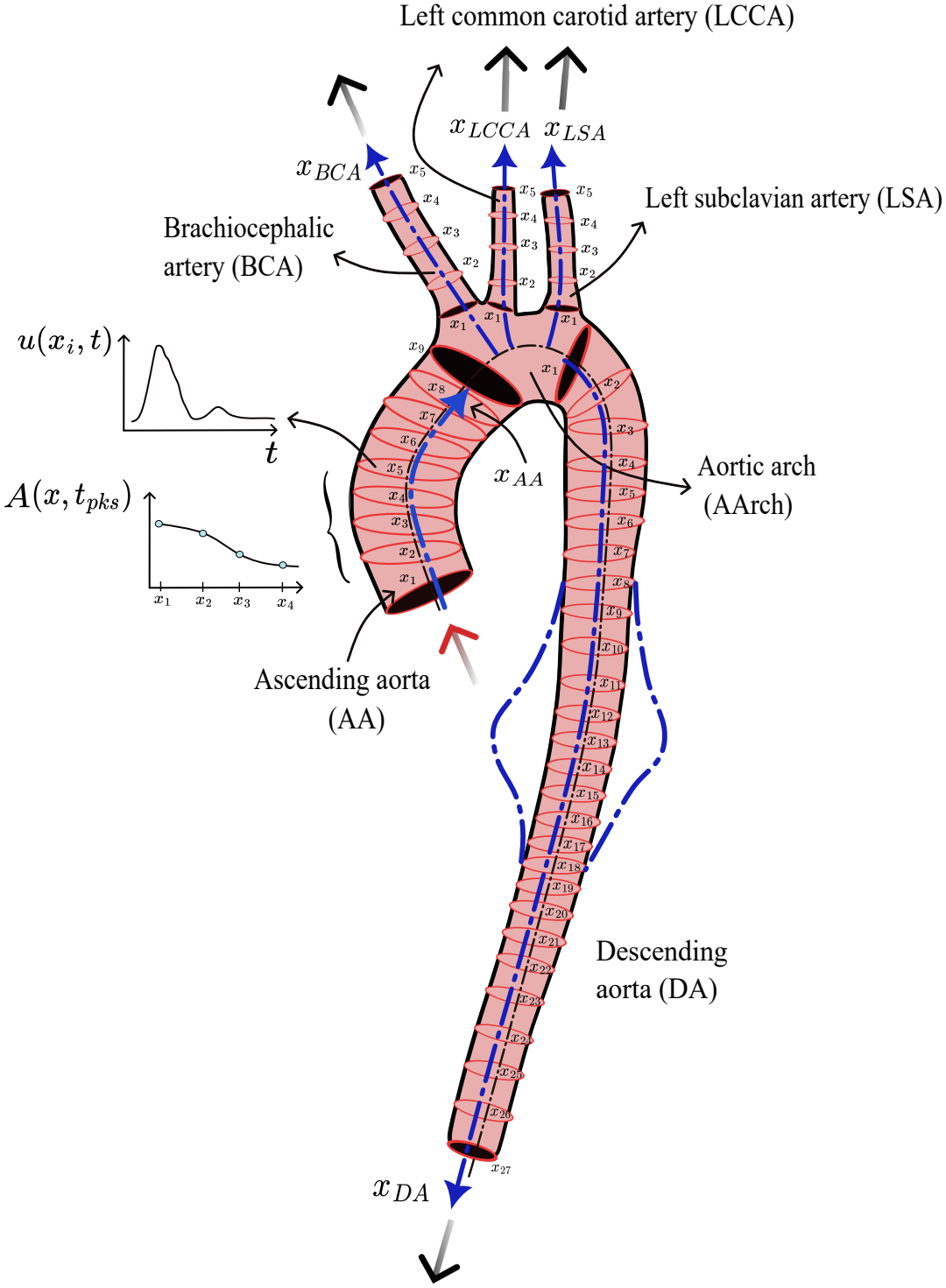
Test case A. Representation of the different arteries of the thoracic aortic network (Ascending Aorta (AA), Aortic Arch (AArch), Descending Aorta (DA), including the three upper cerebral branches: Brachiocephalic artery (BCA), Left common carotid artery (LCCA) and Left subclavian artery (LSA). Training data is extracted from in-silico FV solver at the depicted cross-sections. Cross sections separating different vessels are coloured in black. DA dilation occurring in Test case A2 is represented in dashed blue lines along the original healthy young adult DA.

In Test case A, we use the 1D-FV solver to generate an in-silico dataset at cross-sections *x*_1_ to *x*_27_ (see Table 2 for numerical coordinates). Velocity and peak-systolic area data at these cross-sections are used as training data for the PINN algorithms. For that, we focus on the thoracic aortic network in its main arteries: AA, BCA, LCCA, LSA and DA, and consider them separately. We ensure that our dataset contains only the variables that are included in the subsequent in-vivo MRI signals in Test case B and in-vivo Echo-Doppler signals in Test case C. This ensures consistency across the different Test cases and allows for a more realistic evaluation of the model’s applicability in real clinical scenarios.

The considered datasets consist of two variables: lumen cross-sectional area at peak-systolic time along densely sampled sections along the aortic centerline and velocity data for the whole cardiac cycle at densely sampled sections along the aortic centerline.

The area data can be classified into two types: data recorded at the local peak-systolic time 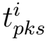 for each location *i*, i.e., the instant at which the area curve reaches its systolic peak, denoted by 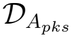; and data recorded at a fixed global systolic time *t*_*sys*_, denoted by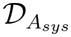. The latter can be used as a rough approximation of 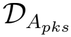 when the local peak-systolic times 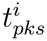 are unavailable and only a single global systolic time is defined. These are defined as

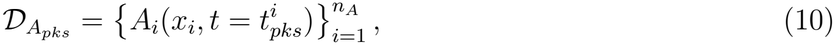

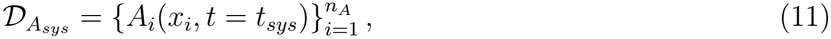

where *n*_*A*_ denotes the number of spatial sampling sections (vessel locations *i*) along the artery. Figure 3 shows the difference between 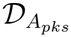 and 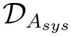 for the in-silico lumen area data obtained from the 1D-FV solver in Test case A.

**Figure 3.**
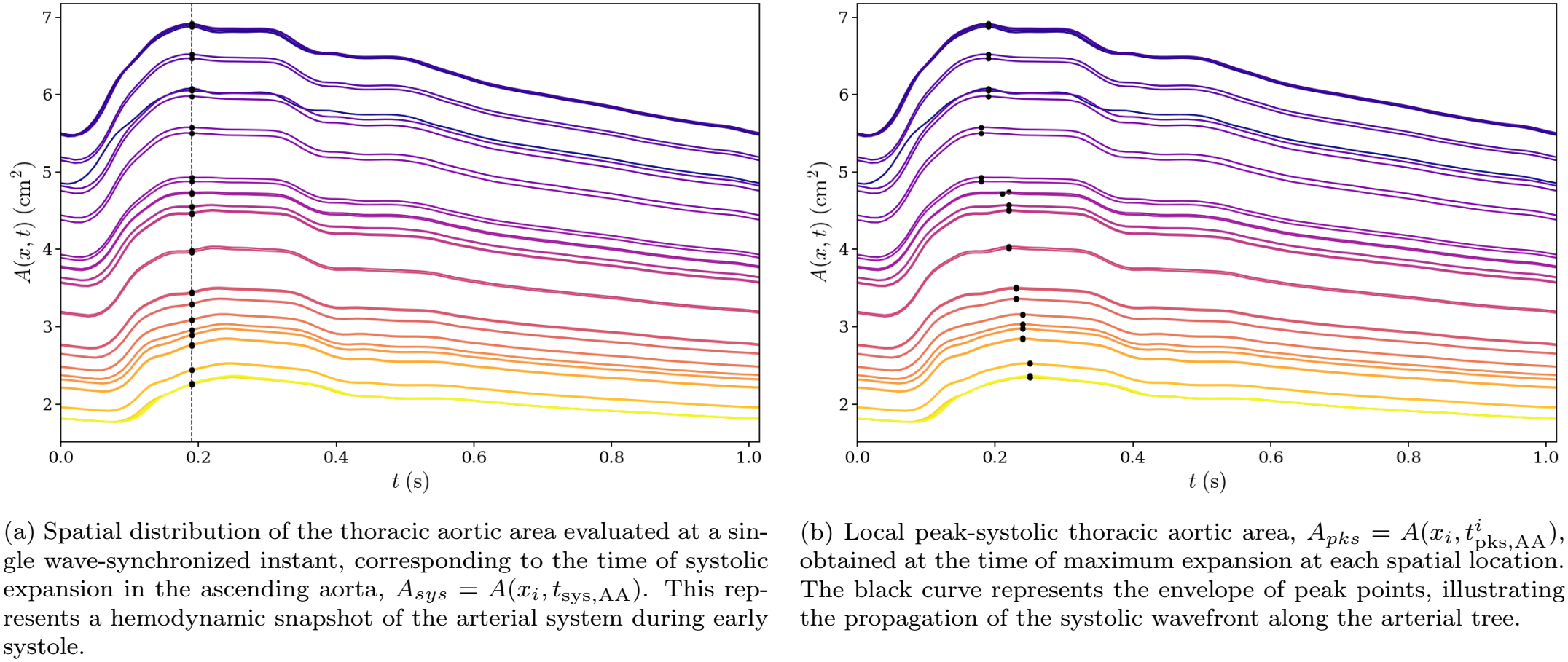
Test case A. Comparison between wave-synchronized systolic area and locally peaked systolic area along the aorta. The difference between *A*(*x*_*i*_, *t*_*sys,AA*_) and 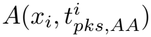 reflects pulse wave travel, regional compliance, and wave reflection phenomena.

The velocity data consist of temporal sequences measured at *n*_*u*_ spatial positions, with *n*_*d*_ time samples at each spatial position:

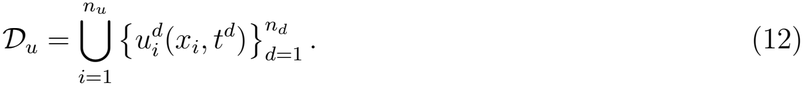

Since clinical measurements are inherently limited, the same set of variables and sampling constraints are imposed on the *in-silico* dataset in Test cases A and B to ensure comparability with the in-vivo dataset and realistic model validation.

#### Test case A1

The results for the reconstruction of the flow *Q*(*x, t*) = *A*(*x, t*)*u*(*x, t*) (left), velocity *u*(*x, t*) (middle) and lumen area *A*(*x, t*) (right) across different segments of the aorta are shown in Figure 4. A separate PINN model is trained for each artery. The top row corresponds to the 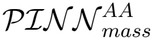 reconstruction for the ascending aorta (AA), and the subsequent rows show the reconstructions for the three upper cerebral branches, BCA, LCCA and LSA. PINN reconstructions for the diastolic lumen area as well as its temporal evolution show agreement with the in-silico data for equally spaced locations along the correspondent arteries. PINN results show good agreement with FV in-silico predictions. Errors between the *PℐNN*_*mass*_ flow rate, velocity and lumen area reconstructions and the FV in-silico predictions are shown in Table 3.

**Table 3:**
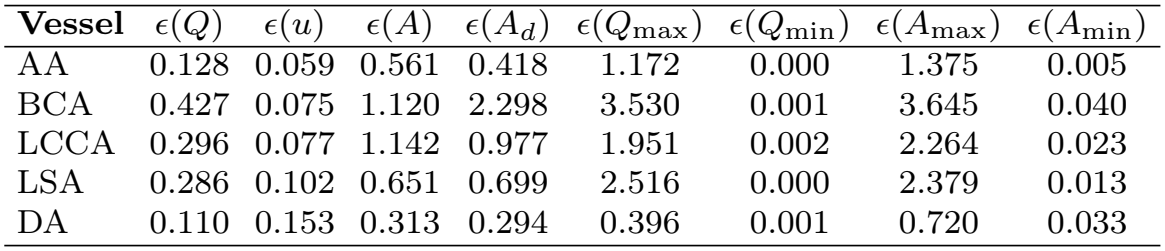
Test case A1. Errors *ϵ* (%) between the *PℐNN*_*mass*_ flow rate, velocity and lumen area reconstructions and the FV in-silico predictions, averaged over the validation locations of each artery.

| **Vessel** | *ϵ*(*Q*) | *ϵ*(*u*) | *ϵ*(*A*) | *ϵ*(*A<sub>d</sub>*) | *ϵ*(*Q*<sub>max</sub>) | *ϵ*(*Q*<sub>min</sub>) | *ϵ*(*A*<sub>max</sub>) | *ϵ*(*A*<sub>min</sub>) |
|---|---|---|---|---|---|---|---|---|
| AA | 0.128 | 0.059 | 0.561 | 0.418 | 1.172 | 0.000 | 1.375 | 0.005 |
| BCA | 0.427 | 0.075 | 1.120 | 2.298 | 3.530 | 0.001 | 3.645 | 0.040 |
| LCCA | 0.296 | 0.077 | 1.142 | 0.977 | 1.951 | 0.002 | 2.264 | 0.023 |
| LSA | 0.286 | 0.102 | 0.651 | 0.699 | 2.516 | 0.000 | 2.379 | 0.013 |
| DA | 0.110 | 0.153 | 0.313 | 0.294 | 0.396 | 0.001 | 0.720 | 0.033 |

**Figure 4.**
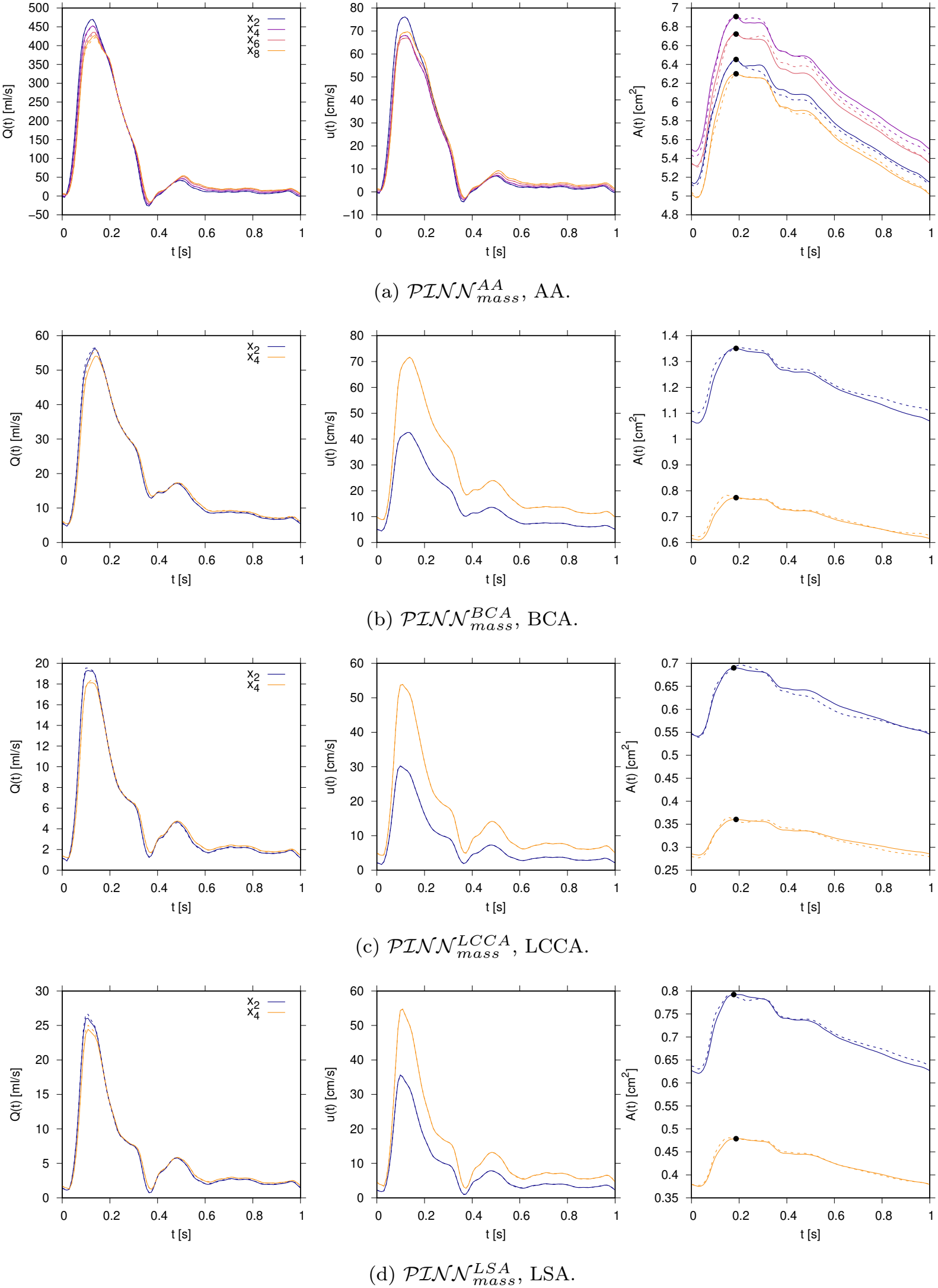
Test case A1. Lumen area reconstruction: *PℐNN*_*mass*_ reconstructions (dashed lines) compared with in-silico data (solid lines) for flow, velocity and lumen area at different locations along (a) the AA, (b) the BCA, (c) the LCCA and (d) the LSA. Colour gradients denote different locations along the artery, with lighter intensities further downstream. Black markers in the lumen area panels indicate the available area measurement at *t*_*pks*_.

Figure 5 shows the PINN predictions for the DA compared against the in-silico data.

**Figure 5.**
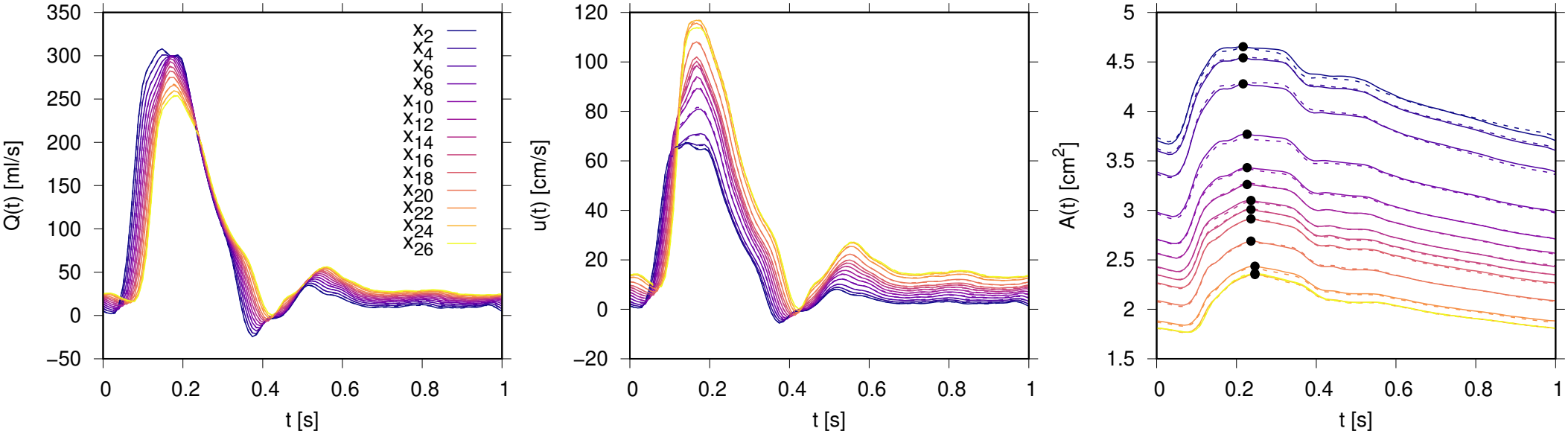
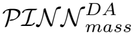 reconstructions (dashed lines) compared with in-silico data (continuous lines) for flow, velocity and lumen area in the DA, at different locations along the artery.

#### Test case A2

The potential of the developed *PℐNN*_*mass*_ algorithm is to find the diastolic lumen diameter of the vessel. This value can be input to a forward solver to obtain fast predictions of the flow and pressure in that vessel. To show the capabilities of the algorithm with more complex geometries and varying stiffness along an artery, we simulate, in the healthy young adults DA, a region of localized arterial stiffening that could correspond, for example, to aortic calcification [11]. In this scenario, the stiffness significantly increases in the central part of DA, but the lumen area remains as in the healthy young adult. This can be related to a stenotic process as in [12]. Figure 6(a) presents the area and stiffness distribution for the aortic stiffening. We denote this case **Scenario A2.1**.

**Figure 6.**
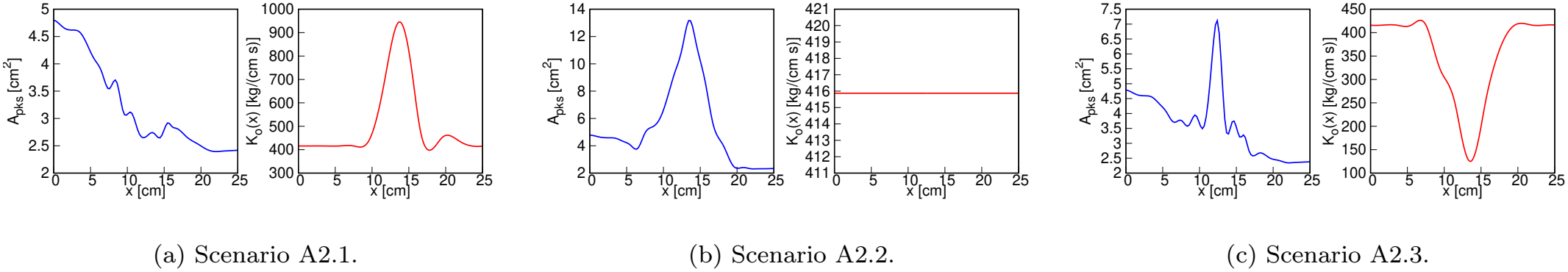
Test case A2. Peak-systolic lumen area *A*(*x, t* = *t*_*pks*_) (left panels) and arterial stiffness *K*_*o*_(*x*) (right panels) along the DA for (a) Scenario A2.1, (b) Scenario A2.2 and (c) Scenario A2.3.

Additionally, we simulate two types of morphological changes in the DA: **Scenario A2.2**, where the stiffness is constant in the central part of DA as in the healthy young adult, but the lumen area increases significantly (geometrical dilation). In the clinical practice, the geometrical dilation could be related to an aneurysm [13]. In **Scenario A2.3**, the stiffness decreases significantly in a certain area of the DA, but the area increases significantly in the region (geometrical dilation + mechanical softening). Figures 6(b) and 6(c) illustrate Scenario A2.2 and A2.3.

The geometrical and mechanical properties used in the three scenarios are summarized in Table 4.

**Table 4:** Test case A2. Diastolic radii *r*_*i*_ and reference pulse wave velocity *c*_*oi*_ at the axial positions *x*_*i*_ for each scenario (A2.1, A2.2, A2.3). The *x*_*i*_ coordinates are identical to the other subcases of Test case A (see Table 2). Morphological and mechanical changes due to the ballooning in *r* and PWV are indicated in red.

|  | **Diastolic radius *r<sub>i</sub>* (cm)** – only for validation |  |  | ***c<sub>oi</sub>* (m/s)** |  |  |
| *i* | A2.1 | A2.2 | A2.3 | A2.1 | A2.2 | A2.3 |
|---|---|---|---|---|---|---|
| 1 | 1.090 | 1.090 | 1.090 | 4.56 | 4.56 | 4.56 |
| 2 | 1.080 | 1.070 | 1.070 | 4.56 | 4.56 | 4.56 |
| 3 | 1.075 | 1.060 | 1.060 | 4.56 | 4.56 | 4.56 |
| 4 | 1.070 | 1.000 | 1.000 | 4.56 | 4.56 | 4.56 |
| 5 | 1.060 | 0.930 | 0.930 | 4.56 | 4.56 | 4.56 |
| 6 | 1.030 | 1.100 | 1.104 | 4.56 | 4.56 | 4.28 |
| 7 | 1.000 | 1.150 | 1.072 | 4.56 | 4.56 | 4.00 |
| 8 | 0.965 | 1.200 | 1.027 | 5.76 | 4.56 | 3.75 |
| 9 | 0.930 | 1.350 | 0.984 | 5.66 | 4.56 | 3.50 |
| 10 | 0.920 | 1.500 | 0.996 | 5.86 | 4.56 | 3.00 |
| 11 | 0.910 | 1.650 | 0.977 | 6.31 | 4.56 | 2.75 |
| 12 | 0.895 | 1.800 | 0.978 | 6.86 | 4.56 | 2.50 |
| 13 | 0.880 | 1.650 | 0.946 | 6.41 | 4.56 | 2.76 |
| 14 | 0.870 | 1.500 | 1.197 | 5.96 | 4.56 | 3.00 |
| 15 | 0.860 | 1.350 | 1.435 | 5.96 | 4.56 | 3.50 |
| 16 | 0.855 | 1.200 | 0.980 | 5.41 | 4.56 | 3.75 |
| 17 | 0.850 | 0.990 | 0.996 | 4.86 | 4.56 | 4.00 |
| 18 | 0.840 | 1.780 | 0.934 | 4.76 | 4.56 | 4.28 |
| 19 | 0.830 | 0.750 | 0.750 | 4.66 | 4.56 | 4.56 |
| 20 | 0.805 | 0.750 | 0.750 | 4.56 | 4.56 | 4.56 |
| 21 | 0.780 | 0.750 | 0.750 | 4.56 | 4.56 | 4.56 |
| 22 | 0.765 | 0.750 | 0.750 | 4.56 | 4.56 | 4.56 |
| 23 | 0.750 | 0.750 | 0.750 | 4.56 | 4.56 | 4.56 |
| 24 | 0.750 | 0.750 | 0.750 | 4.56 | 4.56 | 4.56 |
| 25 | 0.750 | 0.750 | 0.750 | 4.56 | 4.56 | 4.56 |
| 26 | 0.750 | 0.750 | 0.750 | 4.56 | 4.56 | 4.56 |
| 27 | 0.750 | 0.750 | 0.750 | 4.56 | 4.56 | 4.56 |

*L* = 25.08 cm and *T* = 1.0150 s in all scenarios.

The severity of the dilation can be quantified using the aneurysm dilation ratio 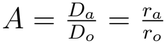, where *D*_*a*_ and *D*_*o*_ denote the local and reference diameters, respectively, and *r*_*a*_ and *r*_*o*_ are the corresponding radii. Clinical studies typically define an aneurysm when the arterial diameter exceeds approximately 1.5 times the normal diameter [13].

Using the radii reported in Table 4, the reference descending aorta radius in the healthy configuration is approximately *r*_*o*_ ≈ 0.90 cm. In **Scenario A2.2**, the maximum radius reaches *r*_*a*_ = 1.80 cm, yielding *A* ≈ 2.0 for a severe aneurysmal dilation with approximately a 100% increase in diameter relative to the healthy vessel. In contrast, **Scenario A2.3** reaches a maximum radius of *r*_*a*_ = 1.435 cm, resulting in *A* ≈ 1.59, which corresponds to a moderate aneurysmal dilation.

The mechanical behaviour is controlled through the reference local PWV *c*_*oi*_, which is related to arterial stiffness through the 1D pressure–area relation. In Scenario A2.1, *c*_*oi*_ increases locally up to 6.86 m/s, indicating strong arterial stiffening, whereas in Scenario A2.3 the wave speed decreases locally to 2.50 m/s, representing a mechanically weakened arterial wall. This combination of dilation and reduced stiffness mimics the structural degradation typically observed in aneurysmal disease.

Table 4 shows the employed in-vivo geometrical segmentation along the thoracic aortic centerline *x* of the healthy young adult in [3] for Test case A. Diastolic radii are only used for validation. Values in red color correspond to the mechanical and morphological changes induced in the geometry. Coordinates for the training and validation data are identical to Test case A1.

Table 5 shows the errors in the three scenarios.

**Table 5:** Summary of errors *ϵ* (%) between the *PℐNN*_*mass*_ reconstructions and the in-silico data for the reference case and scenarios A2.1, A2.2 and A2.3.

| **Descending aorta model** | *ϵ*(*Q*) | *ϵ*(*u*) | *ϵ*(*A*) | *ϵ*(*A<sub>d</sub>*) | *ϵ*(*Q*<sub>max</sub>) | *ϵ*(*Q*<sub>min</sub>) | *ϵ*(*A*<sub>max</sub>) | *ϵ*(*A*<sub>min</sub>) |
|---|---|---|---|---|---|---|---|---|
| Reference case (A1) | 0.1096 | 0.1525 | 0.3131 | 0.2940 | 0.3956 | 0.0010 | 0.7200 | 0.0325 |
| A2.1 | 0.2219 | 0.0118 | 0.9475 | 0.8724 | 2.3661 | 0.0012 | 3.7006 | 0.0099 |
| A2.2 | 0.5016 | 0.0444 | 1.8096 | 2.6143 | 5.0169 | 0.0070 | 7.4272 | 0.0392 |
| A2.3 | 0.9755 | 0.1099 | 3.6811 | 3.1273 | 10.7336 | 0.0121 | 14.2872 | 0.1370 |

Figure 7 shows that the PINN successfully estimates the initial diastolic lumen area in the stiffening Scenario as well as for Scenario A2.2 and A2.3, using only one datapoint corresponding to the lumen area of the DA at 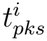 at several DA locations *i* and the velocity data *D*_*u*_. The alterations introduced by these morphological changes significantly distort the flow, yet the PINN is able to reconstruct the flow, velocity and lumen diastolic area, together with its temporal evolution, as shown in Figure 7. Numerical errors for the reconstruction can be found in Table 6.

**Table 6:**
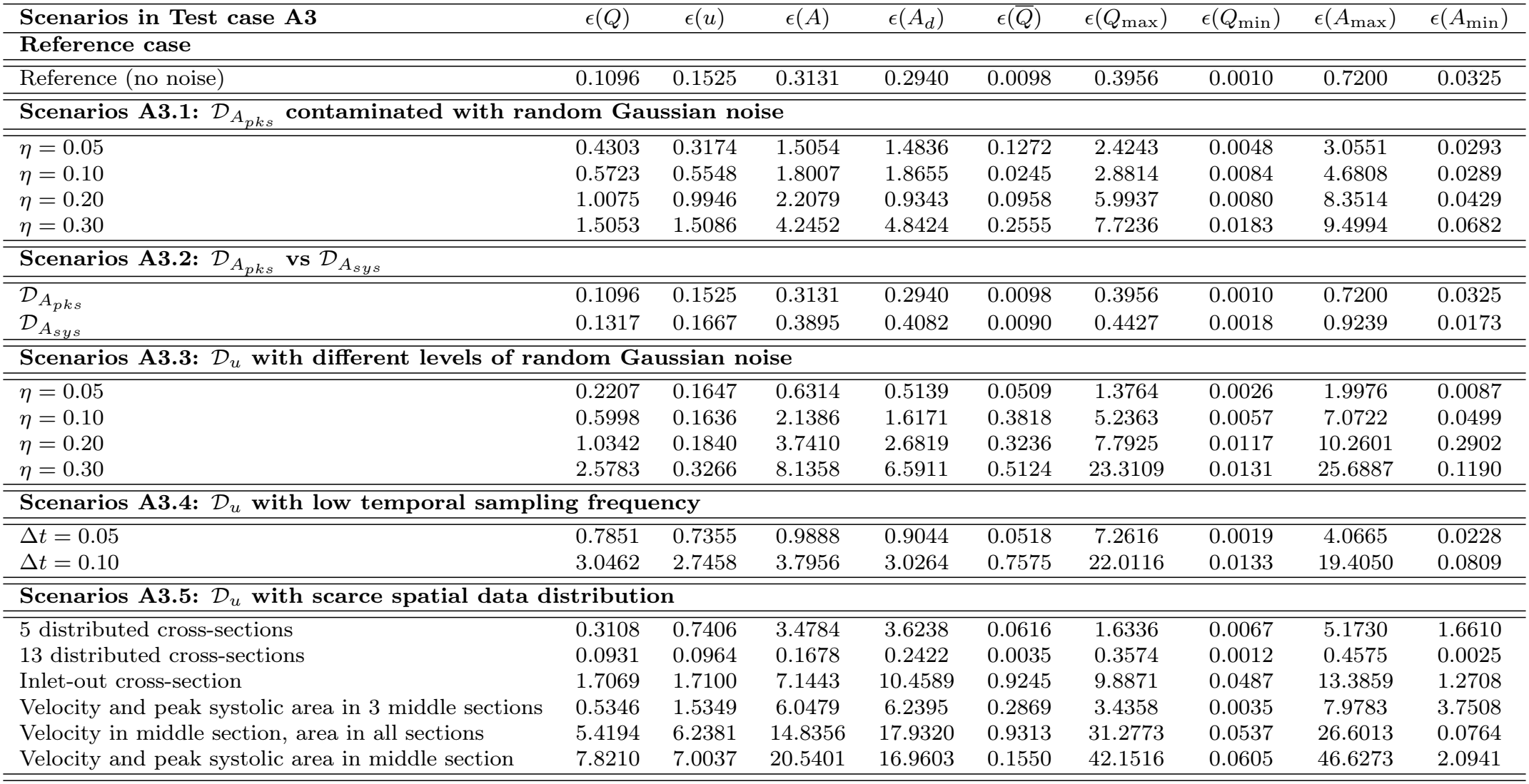
Test case A3. Summary of errors *ϵ* (%) between the *PℐNN*_*mass*_ reconstructions and the in-silico data, for the different scenarios A3.1 to A3.5. The column 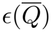 reports the error in the mean flow, computed as the discrete temporal average of *Q*(*t*) and then averaged across locations.

| **Scenarios in Test case A3** | *ϵ*(*Q*) | *ϵ*(*u*) | *ϵ*(*A*) | *ϵ*(*A<sub>d</sub>*) | *ϵ*(*Q̅*) | *ϵ*(*Q*<sub>max</sub>) | *ϵ*(*Q*<sub>min</sub>) | *ϵ*(*A*<sub>max</sub>) | *ϵ*(*A*<sub>min</sub>) |
|---|---|---|---|---|---|---|---|---|---|
| **Reference case** |  |  |  |  |  |  |  |  |  |
| Reference (no noise) | 0.1096 | 0.1525 | 0.3131 | 0.2940 | 0.0098 | 0.3956 | 0.0010 | 0.7200 | 0.0325 |
| **Scenarios A3.1:** 𝒟<sub>*A<sub>pks</sub>*</sub> **contaminated with random Gaussian noise** |  |  |  |  |  |  |  |  |  |
| *η* = 0.05 | 0.4303 | 0.3174 | 1.5054 | 1.4836 | 0.1272 | 2.4243 | 0.0048 | 3.0551 | 0.0293 |
| *η* = 0.10 | 0.5723 | 0.5548 | 1.8007 | 1.8655 | 0.0245 | 2.8814 | 0.0084 | 4.6808 | 0.0289 |
| *η* = 0.20 | 1.0075 | 0.9946 | 2.2079 | 0.9343 | 0.0958 | 5.9937 | 0.0080 | 8.3514 | 0.0429 |
| *η* = 0.30 | 1.5053 | 1.5086 | 4.2452 | 4.8424 | 0.2555 | 7.7236 | 0.0183 | 9.4994 | 0.0682 |
| **Scenarios A3.2:** 𝒟<sub>*A<sub>pks</sub>*</sub> **vs** 𝒟<sub>*A<sub>sys</sub>*</sub> |  |  |  |  |  |  |  |  |  |
| 𝒟<sub>*A<sub>pks</sub>*</sub> | 0.1096 | 0.1525 | 0.3131 | 0.2940 | 0.0098 | 0.3956 | 0.0010 | 0.7200 | 0.0325 |
| 𝒟<sub>*A<sub>sys</sub>*</sub> | 0.1317 | 0.1667 | 0.3895 | 0.4082 | 0.0090 | 0.4427 | 0.0018 | 0.9239 | 0.0173 |
| **Scenarios A3.3:** 𝒟<sub>*u*</sub> **with different levels of random Gaussian noise** |  |  |  |  |  |  |  |  |  |
| *η* = 0.05 | 0.2207 | 0.1647 | 0.6314 | 0.5139 | 0.0509 | 1.3764 | 0.0026 | 1.9976 | 0.0087 |
| *η* = 0.10 | 0.5998 | 0.1636 | 2.1386 | 1.6171 | 0.3818 | 5.2363 | 0.0057 | 7.0722 | 0.0499 |
| *η* = 0.20 | 1.0342 | 0.1840 | 3.7410 | 2.6819 | 0.3236 | 7.7925 | 0.0117 | 10.2601 | 0.2902 |
| *η* = 0.30 | 2.5783 | 0.3266 | 8.1358 | 6.5911 | 0.5124 | 23.3109 | 0.0131 | 25.6887 | 0.1190 |
| **Scenarios A3.4:** 𝒟<sub>*u*</sub> **with low temporal sampling frequency** |  |  |  |  |  |  |  |  |  |
| Δ*t* = 0.05 | 0.7851 | 0.7355 | 0.9888 | 0.9044 | 0.0518 | 7.2616 | 0.0019 | 4.0665 | 0.0228 |
| Δ*t* = 0.10 | 3.0462 | 2.7458 | 3.7956 | 3.0264 | 0.7575 | 22.0116 | 0.0133 | 19.4050 | 0.0809 |
| **Scenarios A3.5:** 𝒟<sub>*u*</sub> **with scarce spatial data distribution** |  |  |  |  |  |  |  |  |  |
| 5 distributed cross-sections | 0.3108 | 0.7406 | 3.4784 | 3.6238 | 0.0616 | 1.6336 | 0.0067 | 5.1730 | 1.6610 |
| 13 distributed cross-sections | 0.0931 | 0.0964 | 0.1678 | 0.2422 | 0.0035 | 0.3574 | 0.0012 | 0.4575 | 0.0025 |
| Inlet-out cross-section | 1.7069 | 1.7100 | 7.1443 | 10.4589 | 0.9245 | 9.8871 | 0.0487 | 13.3859 | 1.2708 |
| Velocity and peak systolic area in 3 middle sections | 0.5346 | 1.5349 | 6.0479 | 6.2395 | 0.2869 | 3.4358 | 0.0035 | 7.9783 | 3.7508 |
| Velocity in middle section, area in all sections | 5.4194 | 6.2381 | 14.8356 | 17.9320 | 0.9313 | 31.2773 | 0.0537 | 26.6013 | 0.0764 |
| Velocity and peak systolic area in middle section | 7.8210 | 7.0037 | 20.5401 | 16.9603 | 0.1550 | 42.1516 | 0.0605 | 46.6273 | 2.0941 |

**Figure 7.**
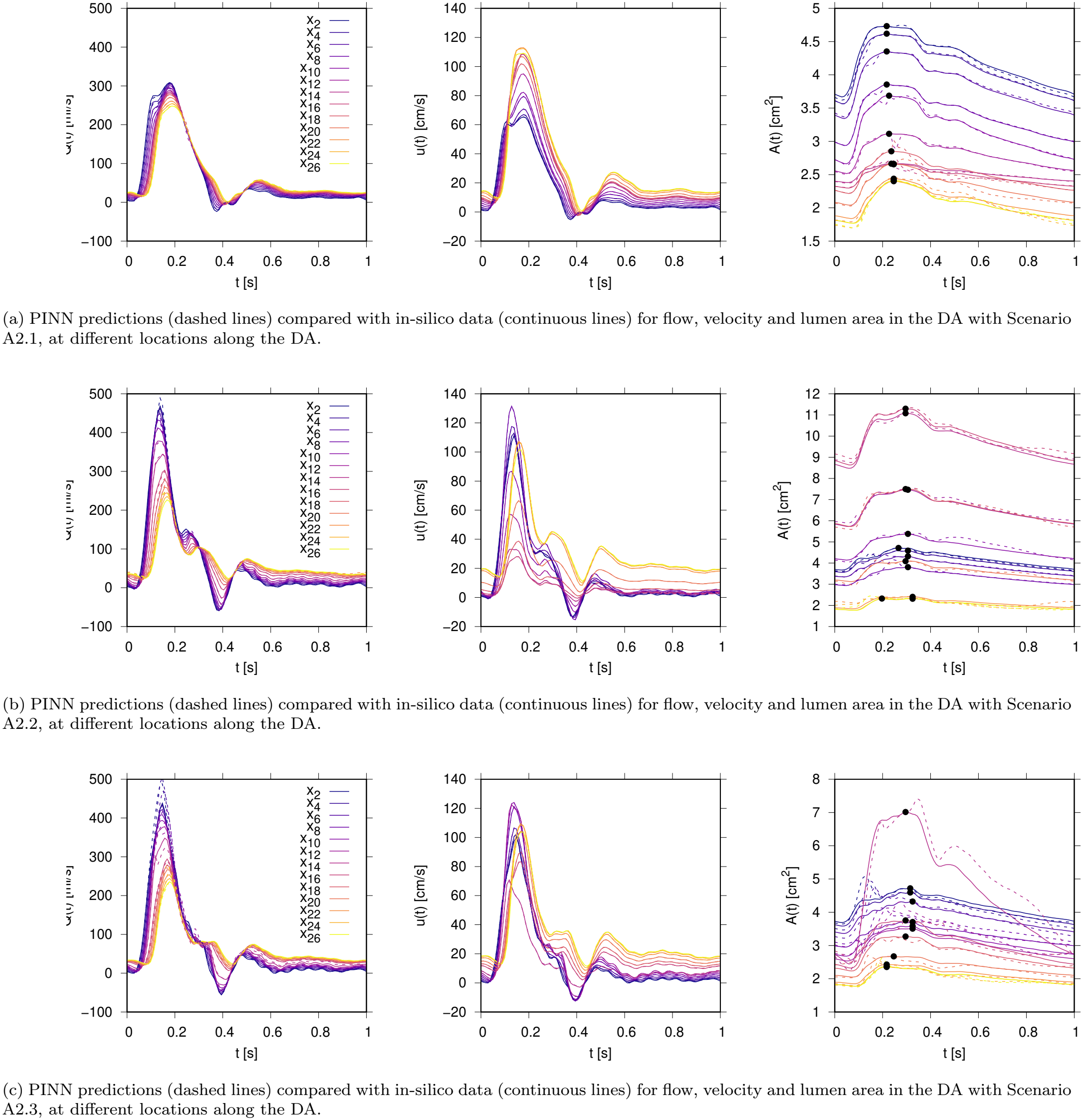
Test case A2: PINN reconstructions (dashed lines) are compared with in-silico data (solid lines) for flow, velocity and lumen area in the DA. Colour gradients denote different spatial locations along the artery, with lighter intensities indicating positions further downstream. Black markers in the lumen area panel indicate the available area measurement at peak-systolic time (*A*_*pks*_).

#### Test case A3

In this section, we perform several numerical experiments in different scenarios, adding noise to the training datasets *D*_*u*_ and 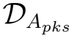, as well as varying its sampling rate in time and space, in order to mimic realistic conditions. Ground truth data is again the in-silico data in the DA. These scenarios are described and results are shown:

- Scenario A3. 1: 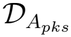 contaminated with random Gaussian noise. In this case, we contaminate the value of *A*_*pks*_ with Gaussian noise. The resulting area signal with added noise *Ã*(*t*) was generated by contaminating the reference data signal *A*(*t*) with additive Gaussian noise as *Ã*(*x, t*_*pks*_) = *A*(*x, t*_*pks*_) + *σ*_*A*_ *ξ*(*x, t*), where *ξ*(*t*) ∼ *N*(0, 1) is a standard normal random variable, 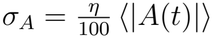 denotes the noise standard deviation, defined as a percentage *η* of the mean absolute value of the signal. Different noise levels were tested, with *η* = 5, 10, 20 and 30%. Figure 8 shows the PINN predictions for the DA (color-gradient points of the right-most figure) against the original in-silico data 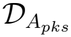 (red points). The PINN area prediction in time is particularly affected by the increasing noise in the peak systolic area, yet the PINN is able to regularize the predicted value of the peak systolic area and not over-fit to noisy area datapoints. This is specially important for outliers, as observed in the area curves predicted by the PINN when *η* = 20%, for example. While for high levels of noise, predictions are significantly distorted, the diastolic value of the area *A*(*x, t* = *t*_*o*_) is reconstructed successfully even for high levels of noise. Table 6 shows the error between the *PℐNN*_*mass*_ flow rate, velocity and lumen area reconstructions and the in-silico data. As expected, errors increase significantly with noise.
- Scenario A3.2: 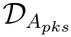 vs 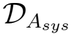. In this scenario, we assume a more realistic dataset where the area can only be measured at a specific time, denoted *t*_*sys*_. In this case, we assume 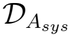 , with *A*_*sys*_ = *A*(*x, t*_*sys*_) and 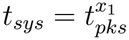, that is, we assume that the selected time instant coincides with the peak systolic time of the inlet of the DA. Figure 9 shows the prediction in this case. The area prediction is almost identical to Figure 5, where 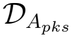 was used. This is because the PWV of the area wave is small in big arteries, such as the DA, hence *t*_*pks*_ does not significantly vary along the DA. In Table 6, we compare the predictions in Test case A1 using *A*_*pks*_. Errors show significant similarity.
- Scenario A3. 3: *D*_*u*_ with different levels of random Gaussian noise. In this scenario, we add noise to the velocity data and evaluate its performance. Figure 10 shows the PINN predictions for the DA compared against the in-silico data when *D*_*u*_ is contaminated with Gaussian noise. The resulting velocity signal with added noise *ũ*(*t*) was generated by contaminating the reference data signal *u*(*t*) with additive Gaussian noise as *ũ*(*x, t*) = *u*(*x, t*) + *σ*_*u*_ *ξ*(*x, t*), where *ξ*(*t*) ∼ *N*(0, 1) is a standard normal random variable, 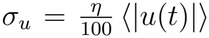 denotes the noise standard deviation, defined as a percentage *η* of the mean absolute value of the signal. Different noise levels were tested, with *η* = 5, 10, 20 and 30%. As Figure 10 shows, results for the reconstruction capture not only the diastolic area (i.e., the area at the beginning of the cardiac cycle, *t*_*o*_), but also the full spatiotemporal evolution of the area *A*(*x, t*)—all inferred from a single area measurement at peak-systolic time, 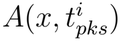 at each location *i*. While predictions for high levels of noise differ increasingly after the peak systolic time, the diastolic value of the area *A*(*x, t* = *t*_*o*_) is reconstructed successfully even for high levels of noise. PINN prediction errors for the different levels of noise are shown in Table 6. As expected, errors increase with noise.
- Scenario A3.4: *D*_*u*_ with low temporal sampling frequency. In some applications, the temporal sampling frequency of the velocity data may be low. In this scenario, we investigate its influence on the PINN predictions. Figure 11 shows the PINN predictions for two different temporal sampling frequencies. The in-silico velocity data points are connected by lines to illustrate the temporal sampling intervals. The area predictions are considerably distorted when the sampling frequency is reduced by a factor of 10, but not significantly when reduced by a factor of 5. Table 6 shows the errors corresponding to the two values of Δ*t*.
- Scenario A3.5: *D*_*u*_ with scarce spatial sampling frequency. In this scenario, we evaluate the PINN when data is available only at specific locations. First, we consider a lower sampling of *D*_*u*_ and 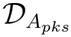 in space, along the DA. In the original scenario of Test case A1, we consider velocity and area data in 27 different sections along the DA. Now we only consider 13 sections distributed along the DA, and another case with 5 sections distributed along the DA. Next, we consider one case where *D*_*u*_ and 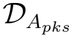 are available only at inlet cross-section *x*_1_ and outlet cross-section *x*_27_. Finally, we analyze three cases where *D*_*u*_ and 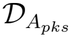 are available only at 3 cross-sections in the middle of the DA, another case when only data is available in the middle cross-section *x*_13_ of the DA, and for the later case, we also analyze when 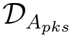 is available at all sections. See cross-section numbering in Table 2. The different cases are ordered by decreasing amount of data. Figure 12 shows the different cases described. When training the PINN using velocity and area in 13 sections (Figure 12, first row), predictions are visually as good as when training with the entire dataset. When training the PINN using velocity and area in only five sections (Figure 12, second row), predictions are worse than when training with the entire dataset, but there is significant similarity in most locations. When training the PINN using only data in the inlet and outlet sections, we observe significant differences between the PINN predictions and the in-silico data, especially for the area curves (Figure 12, third row). When we only train the PINN with the velocity curve in the middle section and the peak-systolic area datapoints in all sections, we observe high discrepancies between PINN predictions and in-silico data, especially in the area curves (Figure 13, third row). Finally, when we only train the PINN with the velocity and peak-systolic area curves in the middle section, we observe even higher discrepancies between PINN predictions and in-silico data, especially in the area curves (Figure 13, first, second row), because now the PINN cannot fit the area peak-systolic datapoints. The PINN also fails if the velocity curve is provided only at the middle section, even if all area systolic points are provided as training data. PINN prediction errors for the different spatial data distributions are shown in Table 6. As expected, errors increase as we decrease the amount of available data.

**Figure 8.**
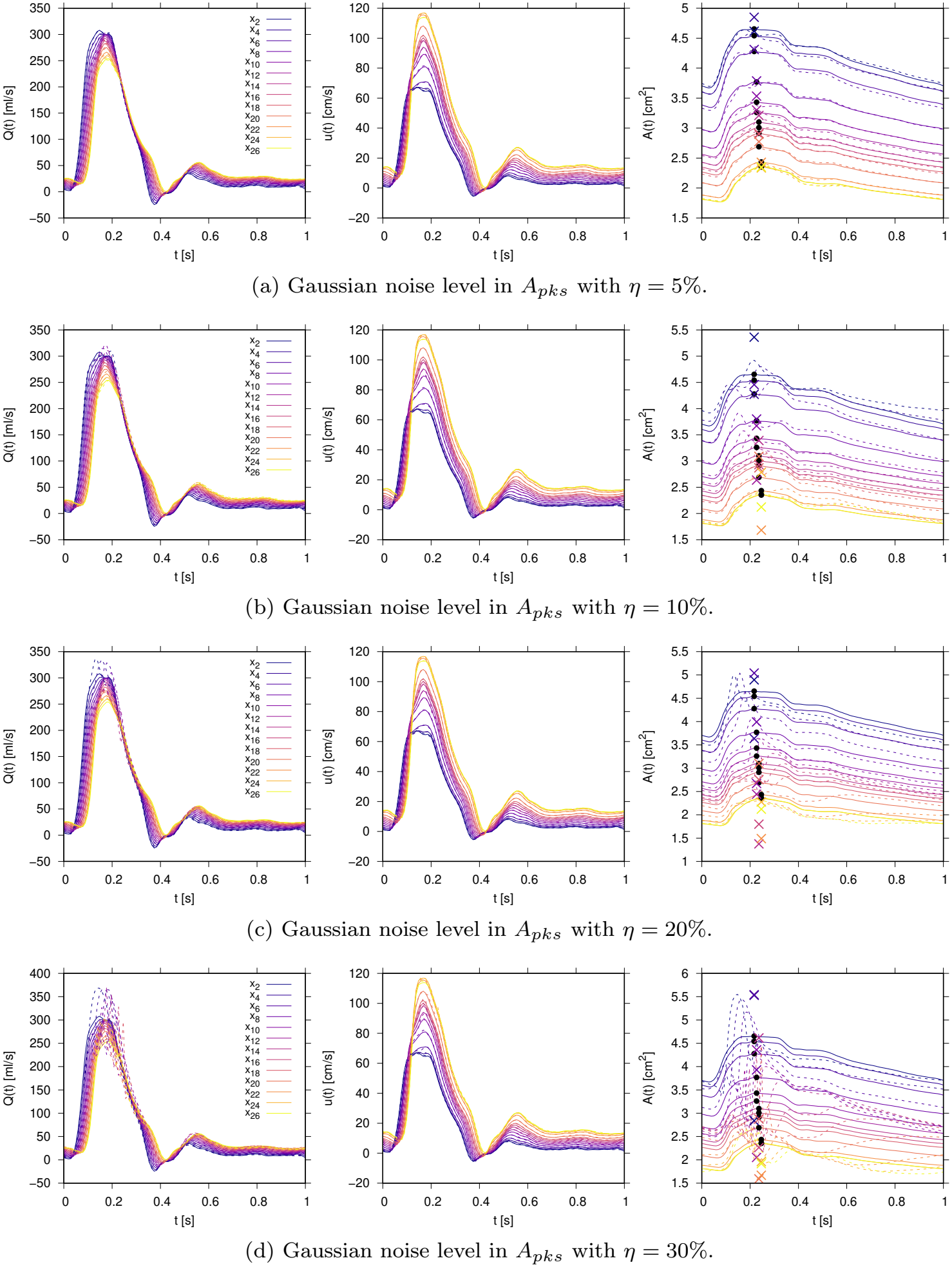
Test case A3.1: PINN reconstructions (dashed lines) are compared with in-silico data (solid lines) for flow, velocity, and lumen area in the different arteries of the thoracic aortic network under different levels of Gaussian noise added to the systolic area datapoints. Color gradients denote different spatial locations along the artery, with lighter intensities indicating positions further downstream. Black point markers in the lumen area panel indicate the noise-free area at peak-systolic time (*A*_*pks*_), while cross markers correspond to the noisy area values used for training and have the same color as their associated curve. Different noise levels of *η* = 5, 10, 20, and 30% were considered.

**Figure 9.**
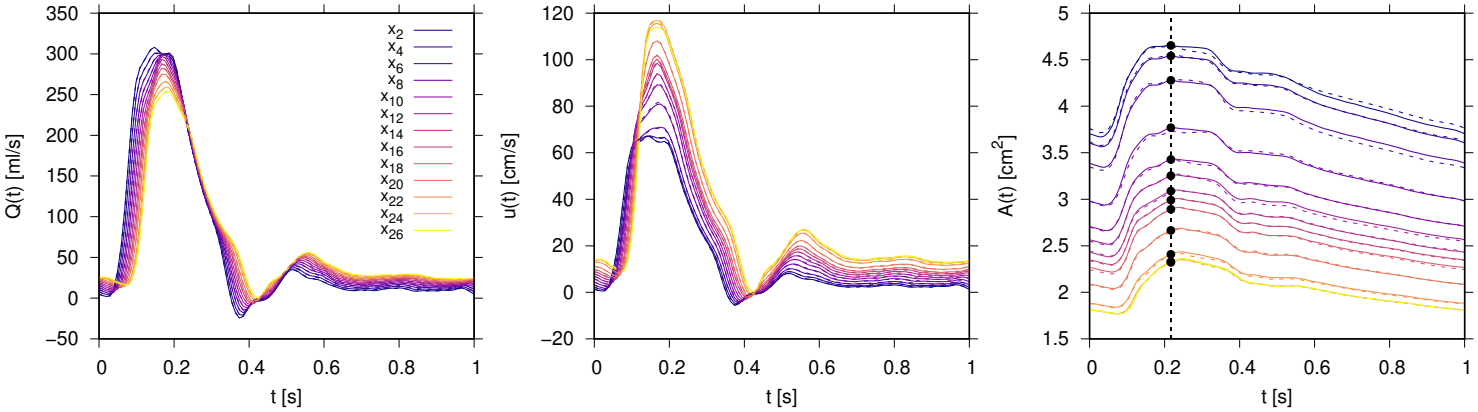
Test case A3.2: PINN reconstructions (dashed lines) compared with in-silico data (solid lines) for flow, velocity, and lumen area in the thoracic aortic network when area is only available at *t*_*sys*_.

**Figure 10.**
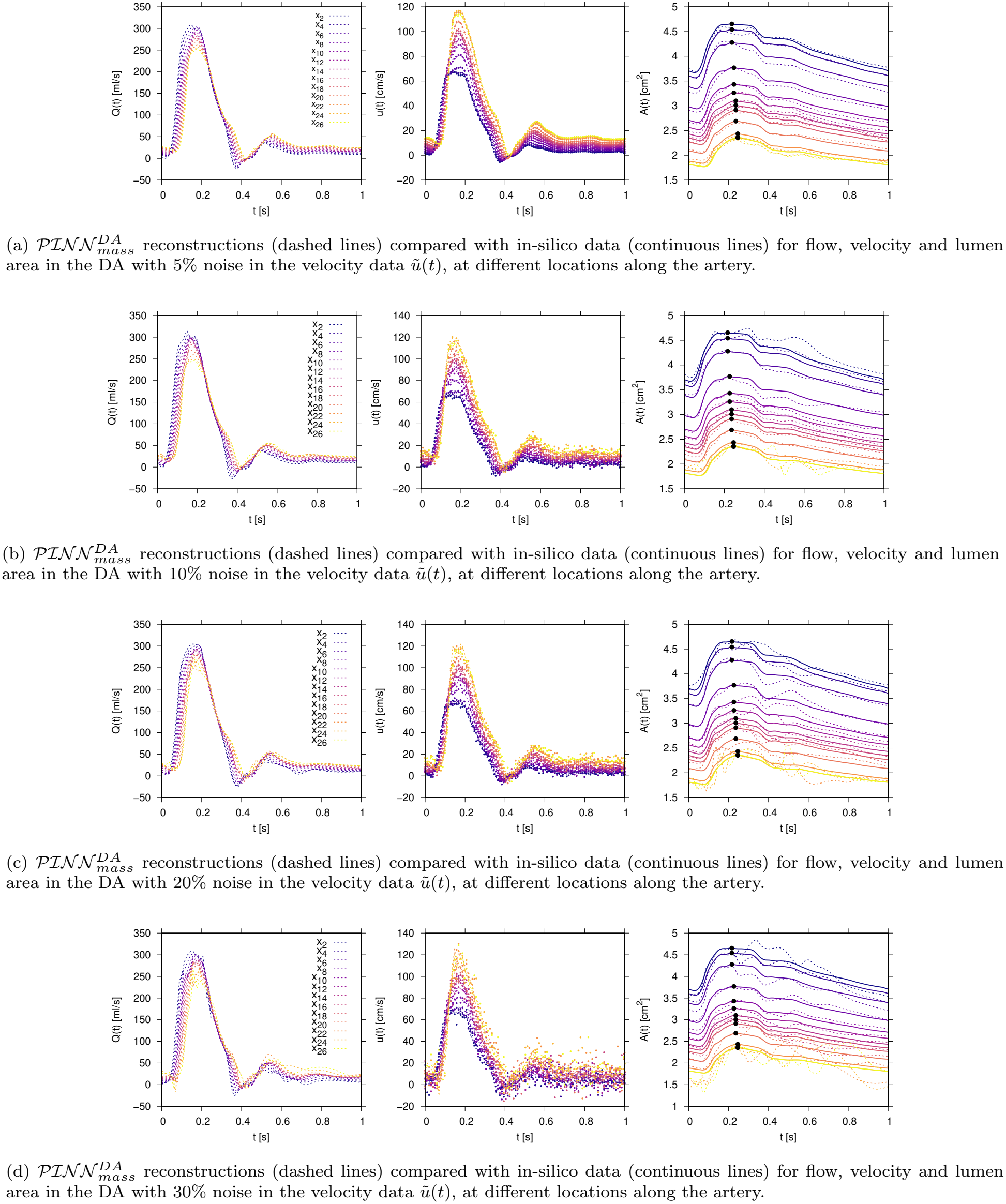
Test case A3.3: PINN reconstructions (dashed lines) are compared with in-silico data (solid lines) for flow, velocity and lumen area in the different arteries of the thoracic aortic network with added Gaussian noise at different levels (5%, 10%, 20%, 30%). Color gradients denote different spatial locations along the artery, with lighter intensities indicating positions further downstream. Black markers in the lumen area panel indicate the available area measurement at peak-systolic time.

**Figure 11.**
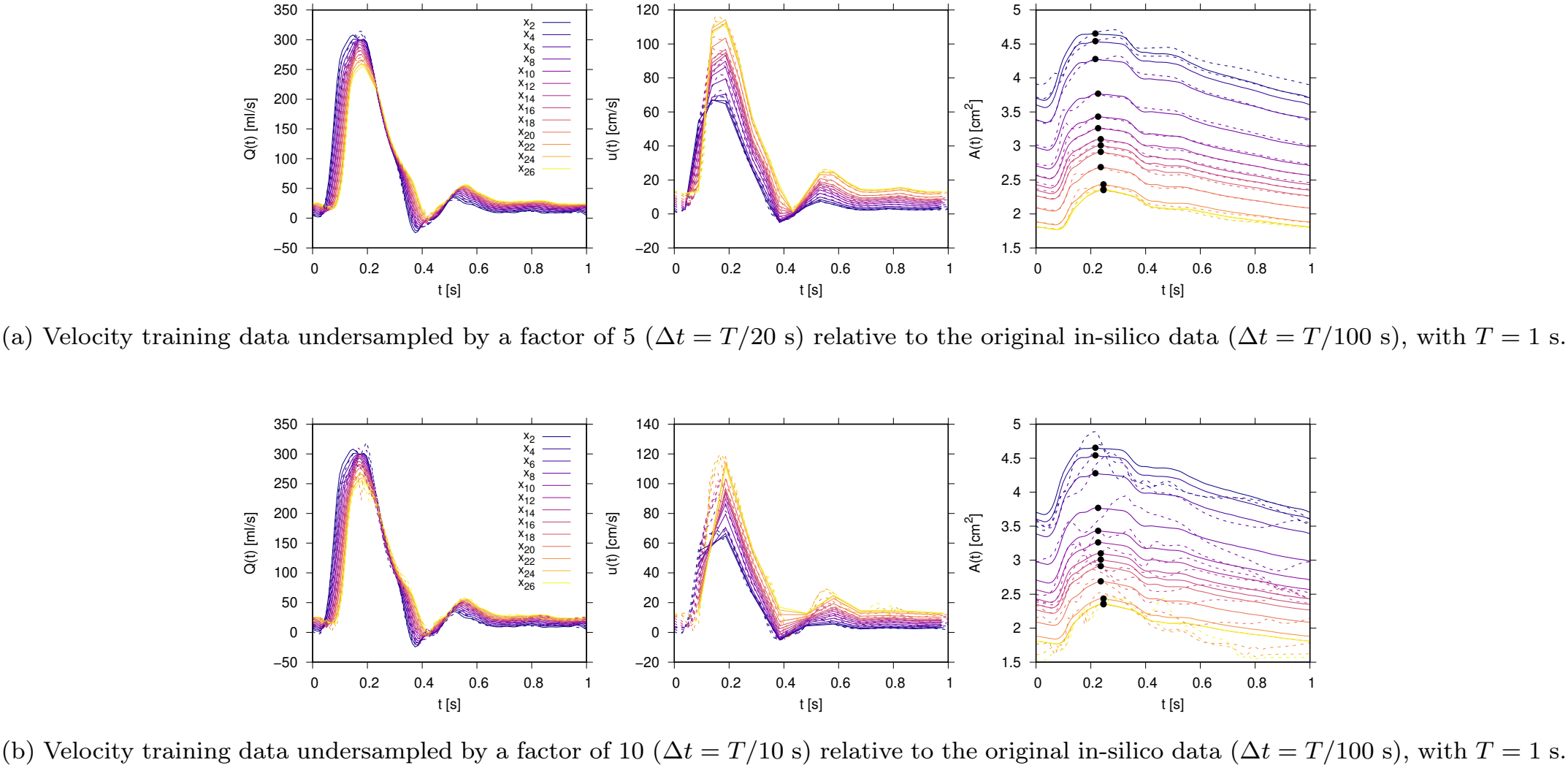
Test case A3.4: PINN reconstructions (dashed lines) compared with in-silico data (solid lines) for flow, velocity, and lumen area in the thoracic aortic network under different velocity downsampling levels.

**Figure 12.**
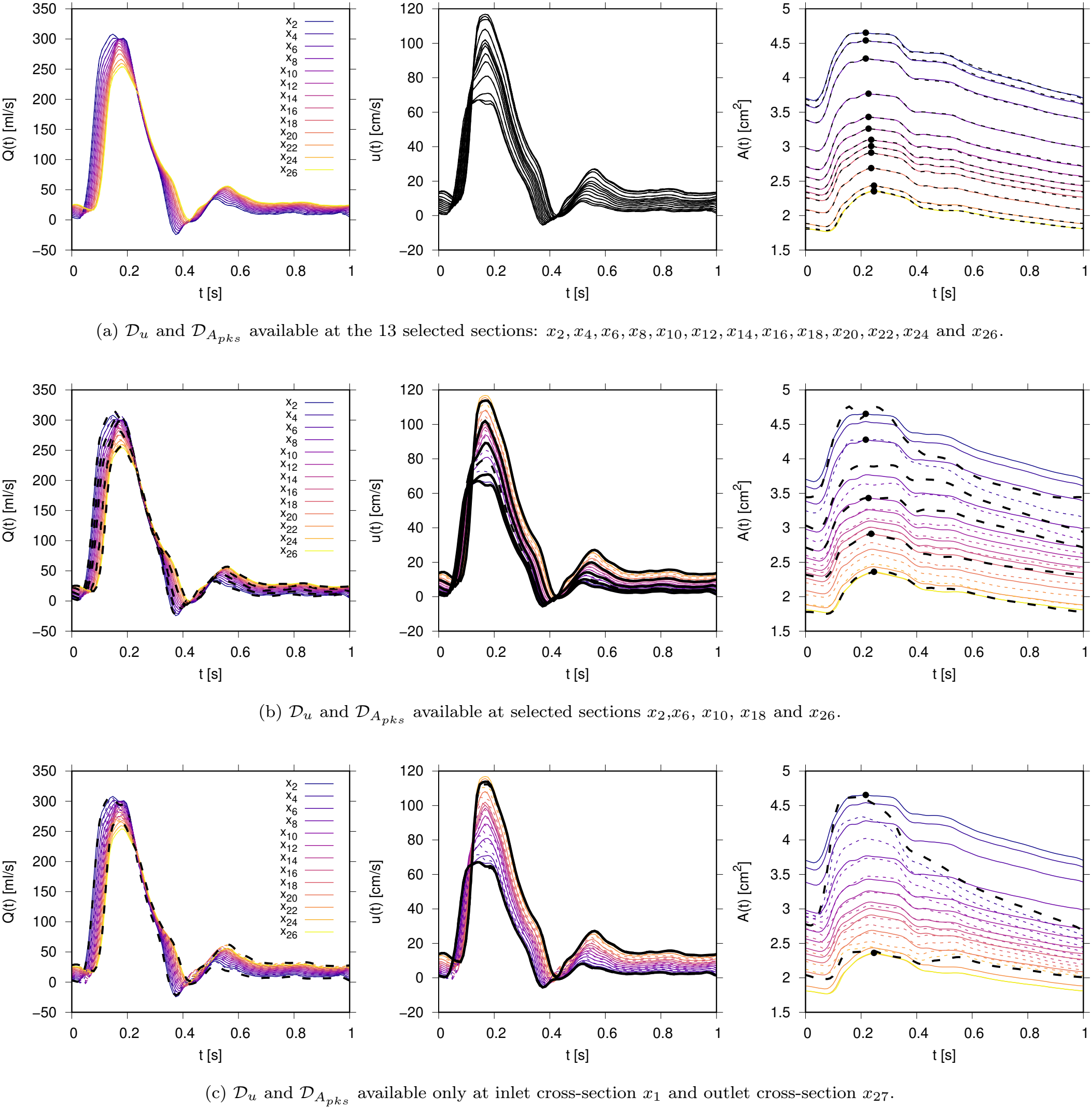
Test case A3.5: PINN reconstructions (dashed lines) compared with in-silico data (solid lines) for flow, velocity, and lumen area in the thoracic aortic network. Black continuous lines indicate velocity data curves, and the PINN predictions in these locations are represented in black dashed line.

**Figure 13.**
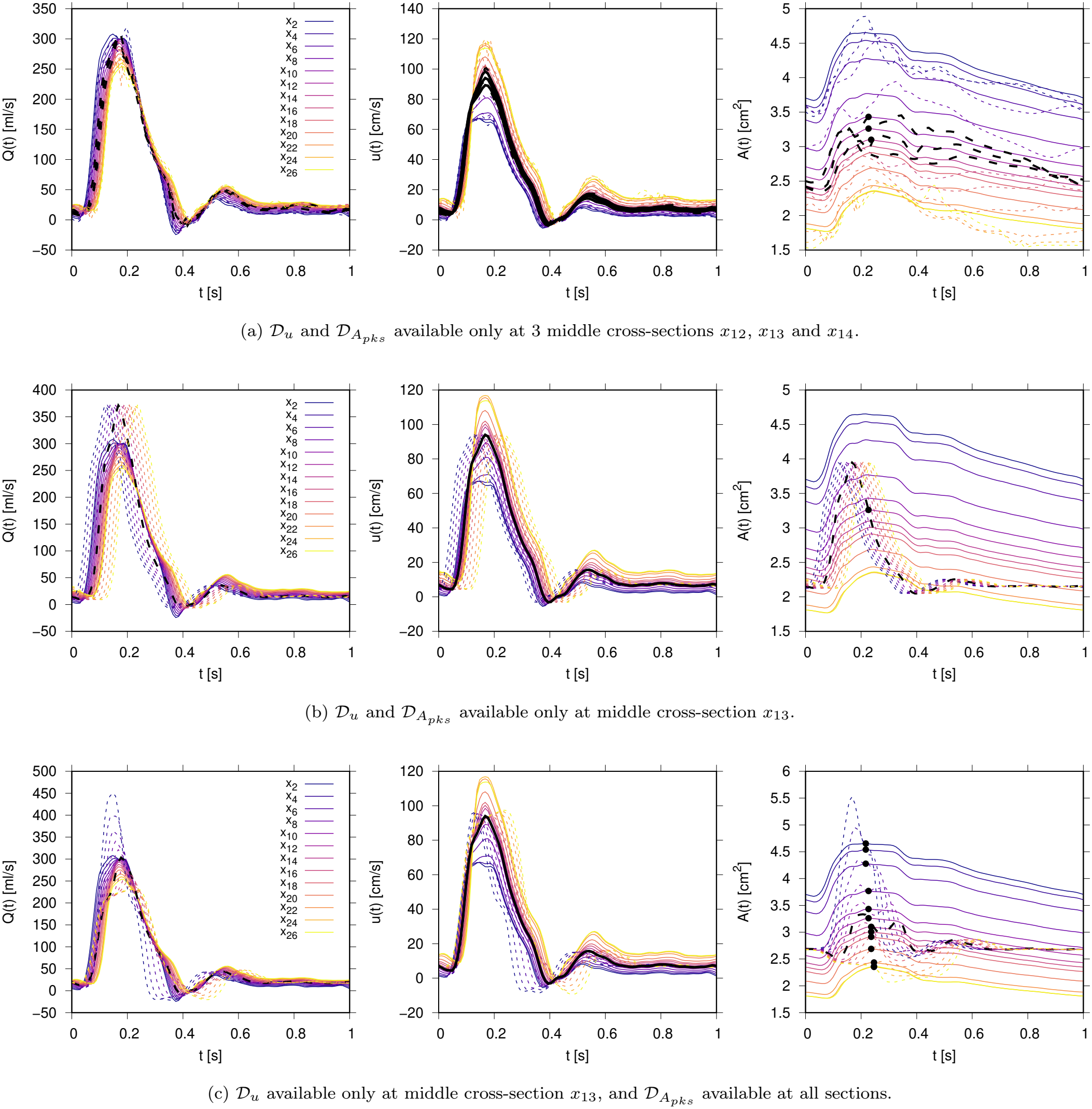
Test case A3.5: PINN reconstructions (dashed lines) compared with in-silico data (solid lines) for flow, velocity, and lumen area in the thoracic aortic network.

### 3.2. Test case B: In-vivo MRI data of a healthy adult thoracic aorta

In this Test case we use the approach described in Section 3.1 to reconstruct the lumen area using in-vivo MRI data sampled at only four sections along the DA. We focus on the DA because the in-vivo measurements of flow rate and lumen area provided in [3] correspond exclusively to this artery: data are recorded at only one section along the AA, whereas four locations are available along the DA. Table 7 shows the sections of Test case A where in-vivo measurements are available, and Figure 14a shows the locations, denoted AA1, DA1, DA2, DA3 and DA4, where the measurements were acquired in [3]. Similarly to Test case A, in Test case B we will use the in-vivo blood flow rate and peak-systolic lumen area at these locations to train the PINN.

**Table 7:** Test case B. Measurement sections D1–D4 along the DA, with their axial coordinates and diastolic radii (global parameters at bottom).

| **Section** |  | **DA** |
|---|---|---|
| **Axial coordinate (cm)** |  |  |
| D1 | *x*<sub>1</sub> | 0.00 |
| D2 | *x*<sub>10</sub> | 8.51 |
| D3 | *x*<sub>16</sub> | 14.52 |
| D4 | *x*<sub>21</sub> | 19.52 |
| **Diastolic radius (cm) - Only used for validation** |  |  |
| D1 | *r*<sub>1</sub> | 1.090 |
| D2 | *r*<sub>10</sub> | 0.920 |
| D3 | *r*<sub>16</sub> | 0.855 |
| D4 | *r*<sub>21</sub> | 0.750 |
| *c<sub>o</sub>* (m/s) |  | 4.56 |
| *L* (cm) |  | 25.08 |
| *T* (s) |  | 1.0150 |

**Figure 14.**
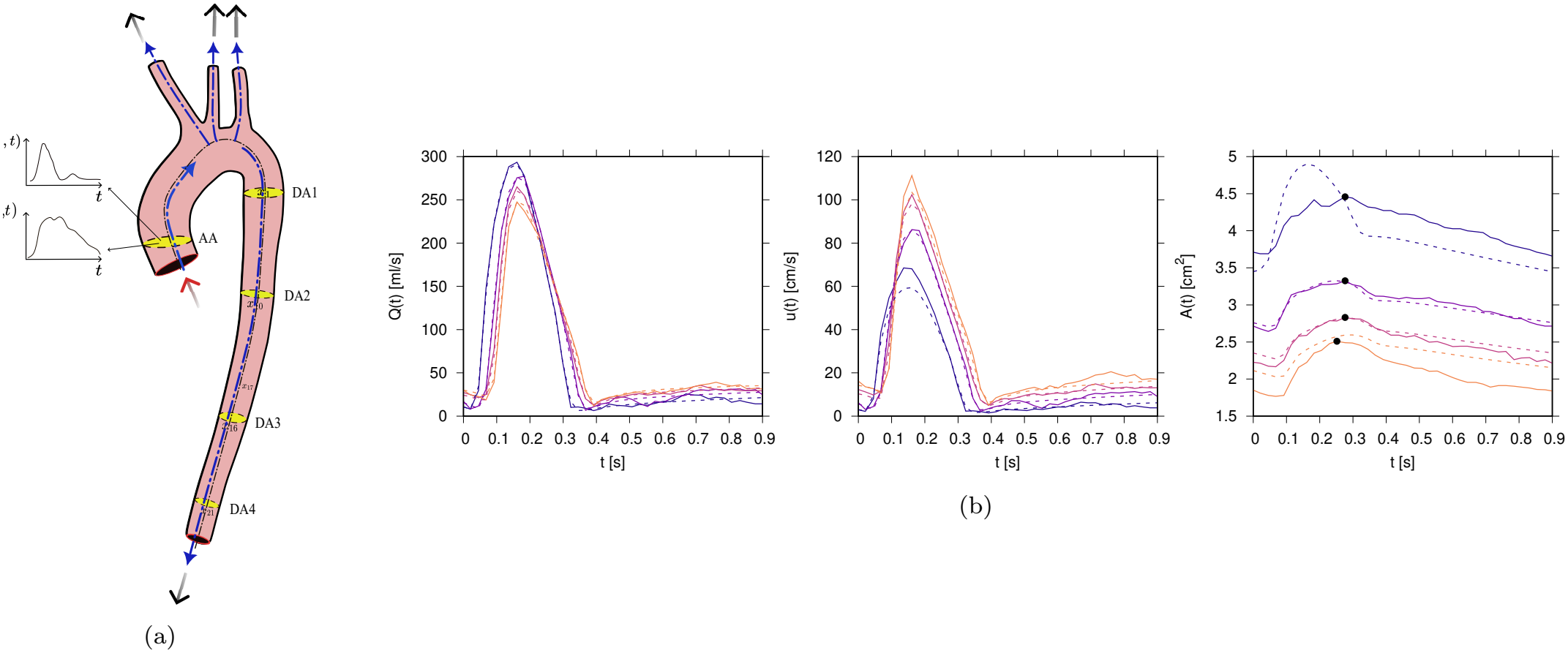
Test case B. (a) Flow and lumen area measurement locations along the thoracic aorta, acquired with MRI in [3]. (b) *PℐNN*_*mass*_ flow, velocity and lumen area reconstructions versus in-vivo noisy measurements. Colour gradients denote different locations along the artery, with lighter intensities further downstream.

The in-vivo data were acquired in [3] on a young healthy male volunteer (27 years) with a 1.5 T MRI scanner, with the volunteer at rest in the supine position. The 3D aortic geometry was reconstructed from a two-phase 3D SSFP scan, using the diastolic phase. Flow rate waveforms were obtained with ECG-gated phase-contrast MRI (PC-MRI, 40 phases per cardiac cycle) on planes approximately perpendicular to the aortic axis, and analysed with GTFlow (GyroTools LLC). Luminal area waveforms were obtained on the same planes from 2D cine SSFP images, segmented with the automatic tools of ViewForum (Philips Healthcare). Each measurement was acquired during a breath-hold to minimise motion artefacts.

Since measurements are only available at different locations along the DA, we only train the *PℐNN*_*mass*_ model for this artery. The training data consist of the PC-MRI flow rate waveforms, 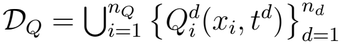, with *n*_*Q*_ = 4 measurement sections (D1–D4, Table 7) and *n*_*d*_ = 40 phases per cardiac cycle, and the peak-systolic lumen area, 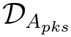 , at the same sections. Since PC-MRI directly provides the flow rate through each measurement plane, we train the PINN with *D*_*Q*_ instead of the cross-sectionally averaged velocity *D*_*u*_ used in Test case A; this avoids computing *u* = *Q/A* from the measured area waveform, whose errors would otherwise propagate into the training data. We therefore reconstruct *A*(*x, t*) based solely on the PDE governing mass conservation and the measured flow rate at these locations along the DA. Figure 14b shows the *PℐNN*_*mass*_ reconstructed flow rate, velocity and lumen area, compared with the in-vivo noisy MRI measurements. Results show good agreement, except for sections D1 and D4, where we observe significant differences between the PINN prediction and the in-vivo data.

We also study the PINN reconstruction when data are provided only at the edges of the DA, that is, at cross-sections 1 (inlet) and 4 (outlet). The results at cross-sections 2 and 3 are shown in Figure 15. Surprisingly, the PINN reproduces the data at section 4 better than when data at all sections are provided, while the predictions at sections 1, 2 and 3 remain approximately as good. A possible explanation is that, with less data, the PINN is not forced to overfit the velocity and peak-systolic area at sections 2 and 3, and therefore finds a more regularised reconstruction of the velocity and area curves.

**Figure 15.**
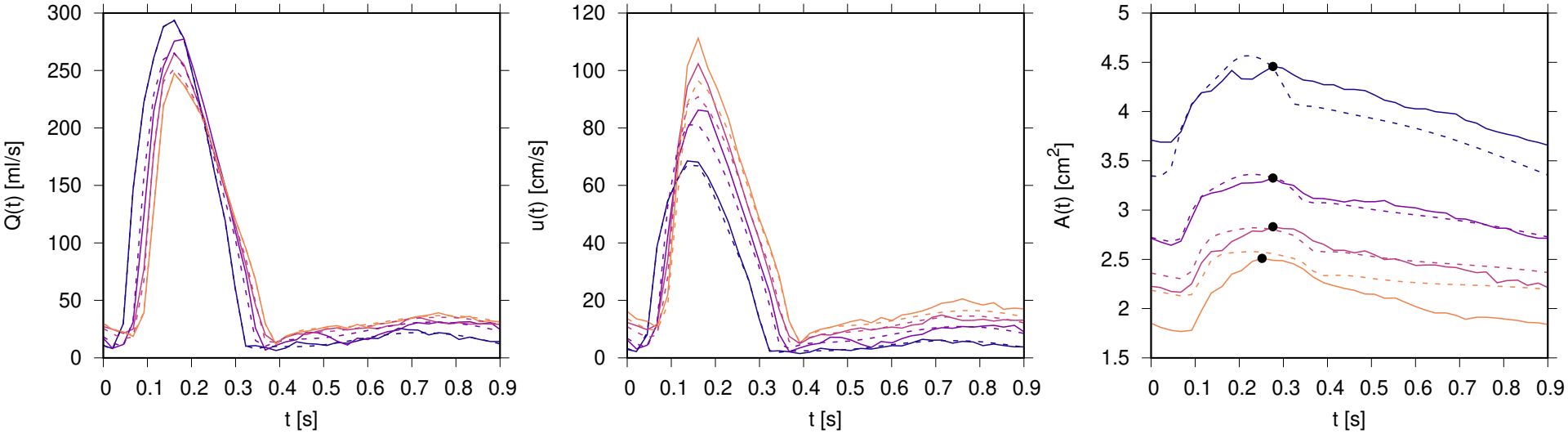
Test case B. *PℐNN*_*mass*_ flow, velocity and lumen area reconstructions versus in-vivo noisy measurements, when the *PℐNN*_*mass*_ is only provided with data at cross-sections 1 (inlet, blue) and 4 (outlet, yellow). Colour gradients denote different spatial locations along the artery, with lighter intensities indicating positions further downstream.

Table 8 shows the errors of the PINN reconstruction of the flow, velocity and lumen area along the DA. The mean errors of the flow rate, velocity and area waveforms lie below 7%, and are very similar in both scenarios. The largest errors correspond to the peak area, *ϵ*(*A*_max_), of 8–9%, consistent with the differences observed at sections 1 and 4.

**Table 8:** Test case B. Errors *ϵ* (%) between the *PℐNN*_*mass*_ flow rate, velocity and lumen area reconstructions and the in-vivo MRI measurements of the thoracic aorta. Errors are averaged across all DA locations.

| **DA Artery** | **Training data** | *ϵ*(*Q*) | *ϵ*(*u*) | *ϵ*(*A*) | *ϵ*(*A<sub>d</sub>*) | *ϵ*(*Q*<sub>max</sub>) | *ϵ*(*Q*<sub>min</sub>) | *ϵ*(*A*<sub>max</sub>) | *ϵ*(*A*<sub>min</sub>) |
|---|---|---|---|---|---|---|---|---|---|
| Test case B | All cross-sections | 1.0558 | 1.8218 | 5.0800 | 5.5403 | 3.0187 | 0.0181 | 9.3714 | 0.9701 |
| Test case B | Cross-sections 1 and 4 | 1.1359 | 1.9779 | 4.5652 | 6.6287 | 5.0613 | 0.0175 | 8.1033 | 0.5606 |

### 3.3. Test case C: In-vivo Echo-Doppler ultrasound data of the left common carotid artery of a young healthy adult

The third test case uses in-vivo measurements acquired by the authors of the paper in a healthy 28-year-old male subject. Echo-Doppler ultrasound recordings were acquired at 13 sections, *x*_1_ to *x*_13_, along the left common carotid artery (LCCA). Each recording provides two simultaneous signals: the blood velocity waveform, from the spectral Doppler image, and the lumen area waveform, from the B-mode image (see Figure 17).

The velocity waveform was obtained by detecting the upper envelope of the Doppler spectrum and converting its pixel coordinates into physical units with the velocity scale of the image. The upper envelope corresponds to the maximum velocity in the vessel cross-section, whereas the 1D model uses the cross-sectional mean velocity. Following [14], a parabolic (Poiseuille) velocity profile was assumed, for which the mean velocity is half the maximum, and the envelope was multiplied by a factor of 0.5. The R peaks of the ECG trace displayed in the recording were used to separate the individual cardiac cycles, which were then averaged in absolute time, without normalising their duration: the cycles differed significantly only in the diastolic interval, owing to a cardio-respiratory arrhythmia observed in the 28-year-old subject.

The lumen area was obtained by segmenting the arterial walls from a region of interest (ROI) in the B-mode ultrasound sequence using an active-contour approach similar to classical *snakes* method [15]. Specifically, the upper and lower lumen boundaries are tracked as continuous spatio-temporal surfaces driven by local image intensity edges and subject to explicit spatial and temporal regularisation constraints,which enforce consistency with vascular anatomy and the expected pulsatile temporal evolution over the cardiac cycle, mitigating spurious noise and ensuring physiological coherence without requiring manual expert annotations. The resulting segmentation, overlaid on the raw B-mode frame together with the 13 Doppler sampling positions and the corresponding maximum-velocity spectral envelope, is illustrated in Fig. 17. The instantaneous diameter *D*(*t*) is defined as the distance between the segmented upper and lower walls perpendicular to the flow direction, converted from pixels to physical units via the image’s spatial scale. Assuming an approximately circular cross-section, the area is 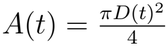. Velocity and area were then synchronised. The foot of the selected velocity pulse was located with the tangent-intersection method, and the same method was applied to the area waveform. Since both signals are recorded at the same location, their feet are expected to coincide, so the area waveform was shifted in time to align the two feet, and the area segment was extracted over the same time window as the velocity pulse.

For the reconstruction, the full velocity waveform *u*(*t*) is used as training data at the inlet, middle and outlet sections of the LCCA. At these three sections only a single area value is imposed: the systolic area. The *PℐNN*_*mass*_ then reconstructs the complete area waveform *A*(*t*) at every section, with mass conservation linking the measured velocity to the change of area along the vessel and over the cardiac cycle.

To relate the segmented geometry to the blood flow, pulsed-wave Doppler recordings were acquired at 13 approximately equidistant sections along the imaged arterial segment. They are numbered from 1 (right end of the field of view) to 13 (left end). For each recording, the maximum-velocity envelope was extracted automatically from the Doppler spectrum. The vertical pixel axis was calibrated against the scanner’s velocity scale, using the 0 and 100 cm/s reference marks as shown in Fig. 16. In each case the position of the sample volume is indicated on the B-mode region, together with the corresponding Doppler spectrum. The spectra show a sharp systolic peak followed by a secondary diastolic wave and sustained forward flow, with a heart rate of approximately 55–56 bpm. The peak systolic velocity is approximately 130 cm/s at section 1 and approximately 103 cm/s at section 13, while the mean envelope velocity remains similar (approximately 56 and 51 cm/s, respectively). Combined with the lumen diameter obtained from the segmentation at each section, these velocity waveforms provide the local flow information needed to characterise the hemodynamics along the vessel.

**Figure 16.**
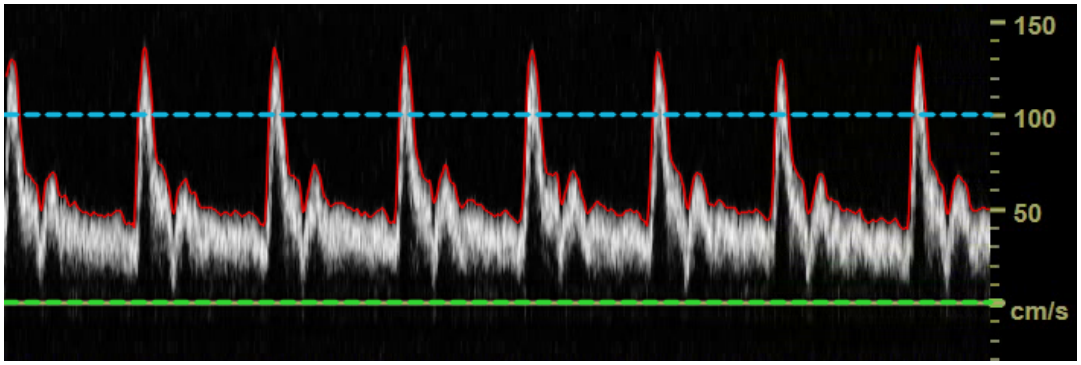
Doppler spectrum with the calibration references at 0 and 100 cm/s (dashed green and cyan) and the extracted maximum-velocity envelope (red)

**Figure 17.**
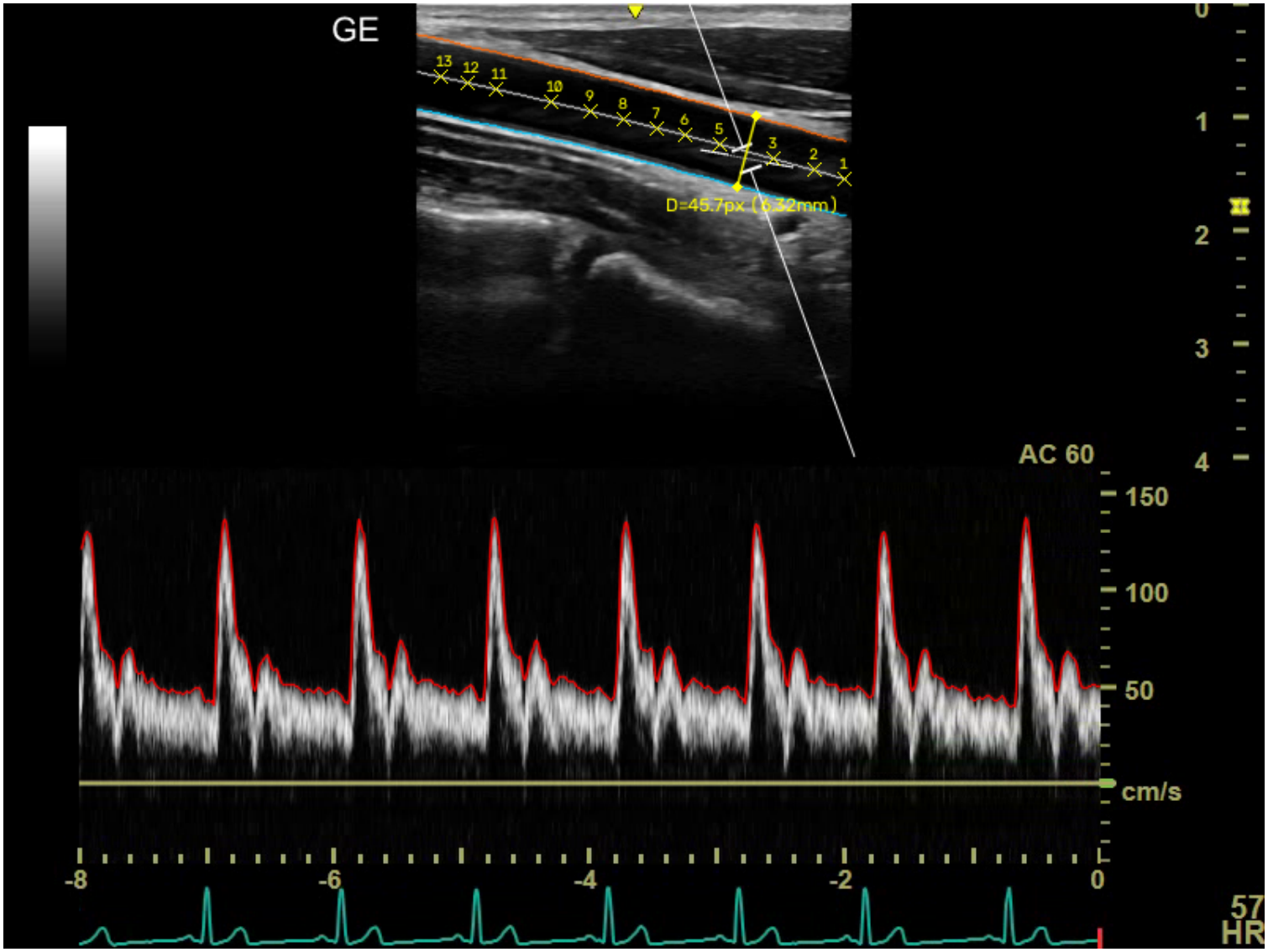
Pulsed-wave Doppler screen from a video taken in section 4. We can see the original B-mode view with the corresponding segmentation overlapped (upper wall in warm tones, lower wall in cool tones), showing also the 13 Doppler sampling positions; the active sample volume is the one with the associated diameter measurement. The lower part shows the Doppler spectrum for the velocity estimation, with the extracted maximum-velocity envelope (red).

Figure 18 compares the velocity waveforms reconstructed by the PINN with the in-vivo measurements at the 13 sections. The PINN reproduces the systolic peak, of approximately 50 to 72 cm/s, together with its timing, the dicrotic notch near *t* ≈ 0.37 s and the diastolic decay towards about 20 to 25 cm/s. The largest deviations occur at the distal sections (*x*_9_, *x*_10_ and *x*_12_), where the PINN underestimates the systolic peak by a few cm/s and the diastolic velocity by about 2 to 3 cm/s.

**Figure 18.**
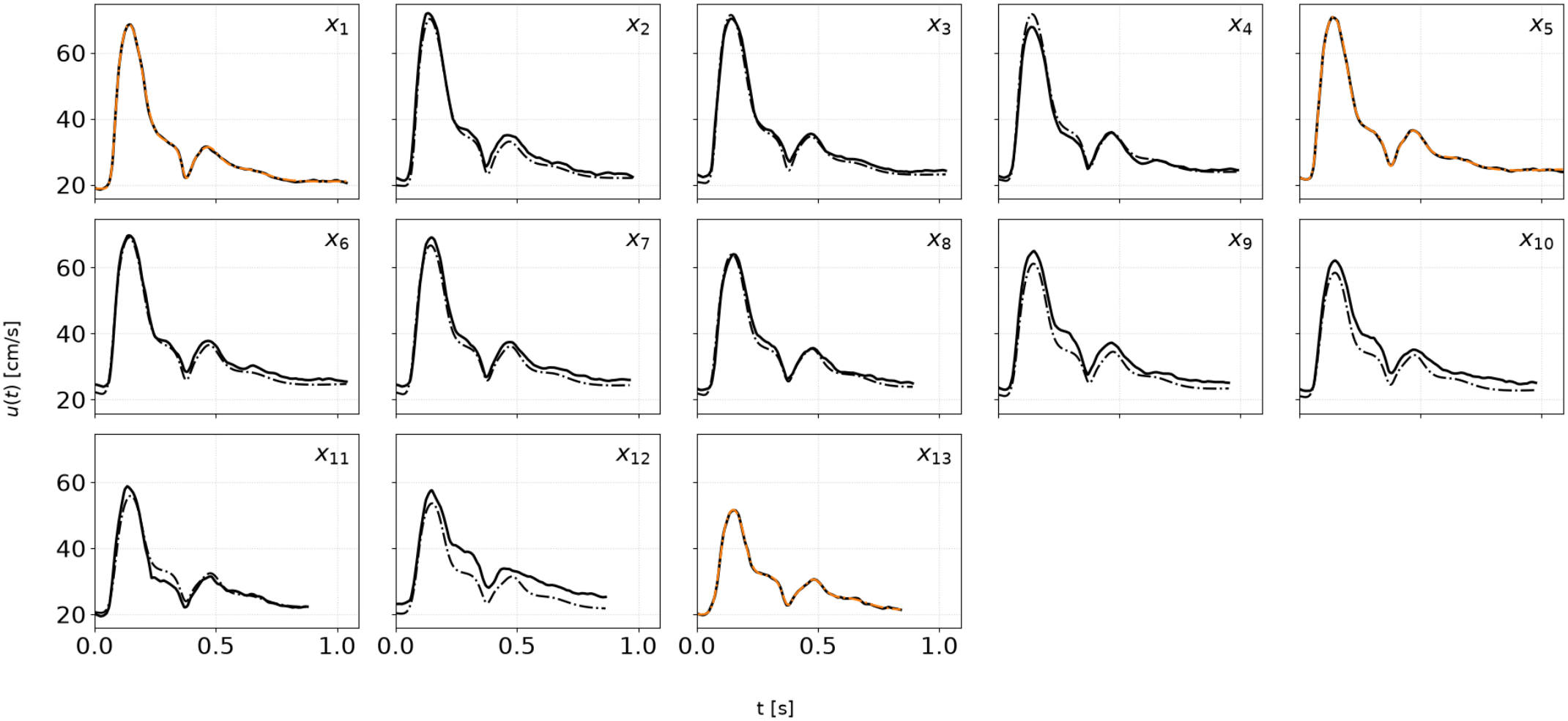
Test case C. Velocity waveforms reconstructed by *PℐNN*_*mass*_ (dash-dotted) versus in-vivo Echo-Doppler measurements (solid) at 13 sections along the LCCA. Velocity curves at sections 1, 5 and 13 used to train the PINN are depicted in orange color.

Figure 19 shows the corresponding lumen area waveforms. The solid lines are the areas segmented from the B-mode images, the dash-dotted lines are the PINN reconstructions and the dots mark the single systolic value imposed at each section. Although only this one area value per section is given as training data to the PINN, the reconstructed waveforms follow the measured ones closely: the systolic expansion, from about 0.24–0.28 to 0.27–0.31 cm^2^, and the subsequent diastolic decrease are captured at all sections. The main discrepancies appear in early systole at sections *x*_3_ to *x*_7_, where the reconstruction starts slightly below the data, and at the most distal sections (*x*_11_ and *x*_13_), where the predicted area peak is delayed and, at *x*_13_, overestimated by about 0.015 cm^2^.

**Figure 19.**
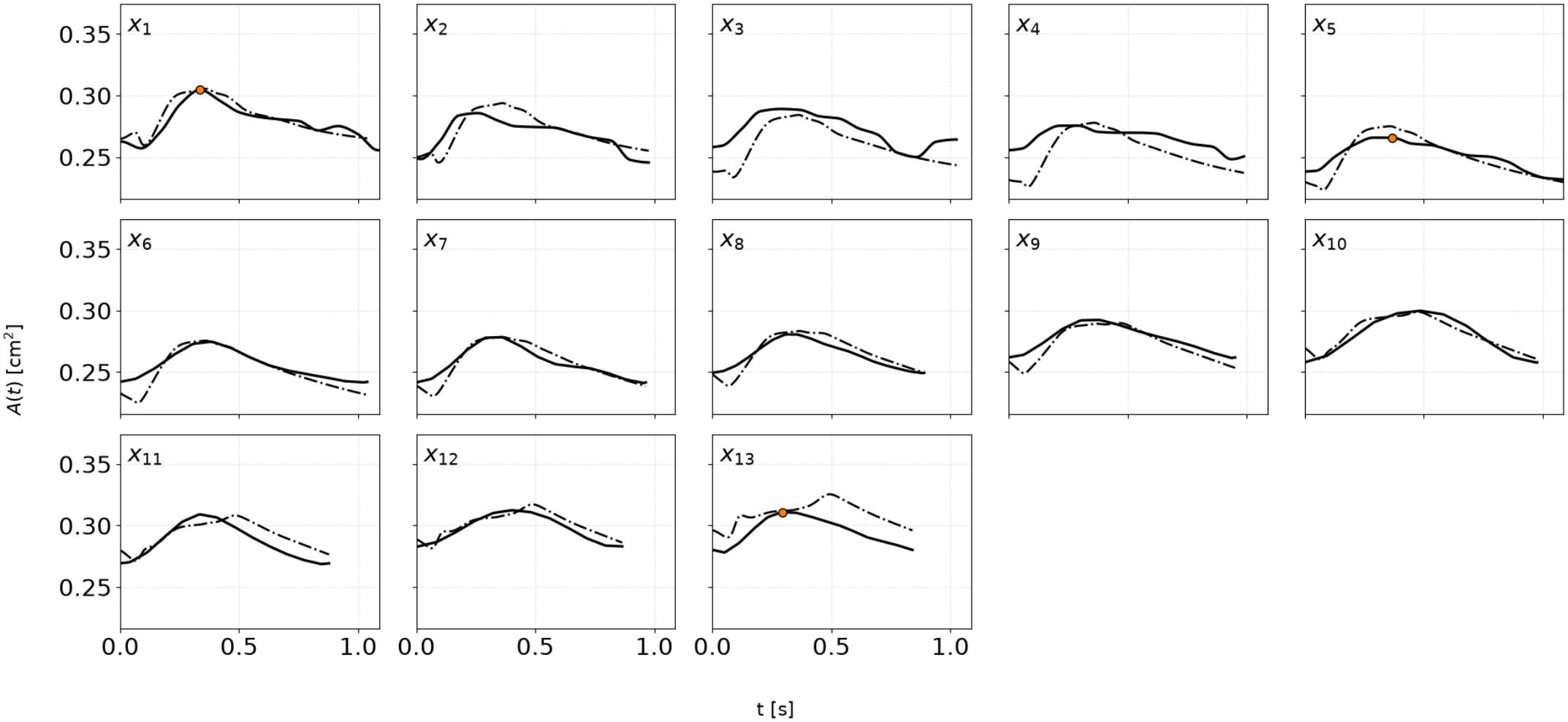
Test case C. Lumen area waveforms reconstructed by *PℐNN*_*mass*_ (dash-dotted) versus the areas segmented from in-vivo B-mode images (solid) at 13 sections along the LCCA. Dots: the single systolic area value imposed at sections 1, 5 and 13, used to train the PINN are depicted in orange color.

These discrepancies must be read in the light of the uncertainty of the in-vivo data, which is inherent to Echo-Doppler acquisitions. The measurements are operator-dependent: the Doppler velocity depends on the insonation angle between the ultrasound beam and the flow, and small errors in its correction translate directly into errors in the velocity amplitude. The pressure applied with the probe can slightly compress the vessel and modify the measured diameter. Motion of the subject, breathing and out-of-plane displacement of the artery change the imaged section during the acquisition. Moreover, the 13 sections are not recorded simultaneously but in successive acquisitions, so they correspond to different cardiac cycles, with variations in heart rate and in the diastolic interval. Finally, the segmented area carries the frame-by-frame noise of the segmentation. As a result, the segmented area waveforms of the different sections are not fully consistent with each other. The PINN, constrained by mass conservation, returns a physically consistent reconstruction that smooths these inconsistencies, which explains why its curves are smoother than the data and why the largest deviations appear where the measured waveforms depart most from their neighbours. Within this uncertainty, the results show that a single systolic area value per section, combined with the velocity waveform, is sufficient to recover the full area waveform along the vessel.

Table 9 quantifies these differences at each section. Averaged over the 13 sections, the errors are 3.1% for the flow rate, 2.5% for the velocity and 2.3% for the lumen area waveform. The area at the systolic and peak-systolic times, where the area information is imposed, is recovered with mean errors of 1.3% and 1.0%, respectively. The largest velocity and flow rate errors, of 4.4–7.1%, appear at the distal stations *x*_9_, *x*_10_ and *x*_12_, in agreement with the underestimation of the systolic peak observed in Fig. 18, whereas the largest area errors, of about 4–4.5%, occur at *x*_3_, *x*_4_ and *x*_13_, where the reconstruction departs from the data in early systole and at the area peak. All errors remain below 7.1%, which is of the order of the uncertainty of the Echo-Doppler measurements discussed above.

**Table 9:**
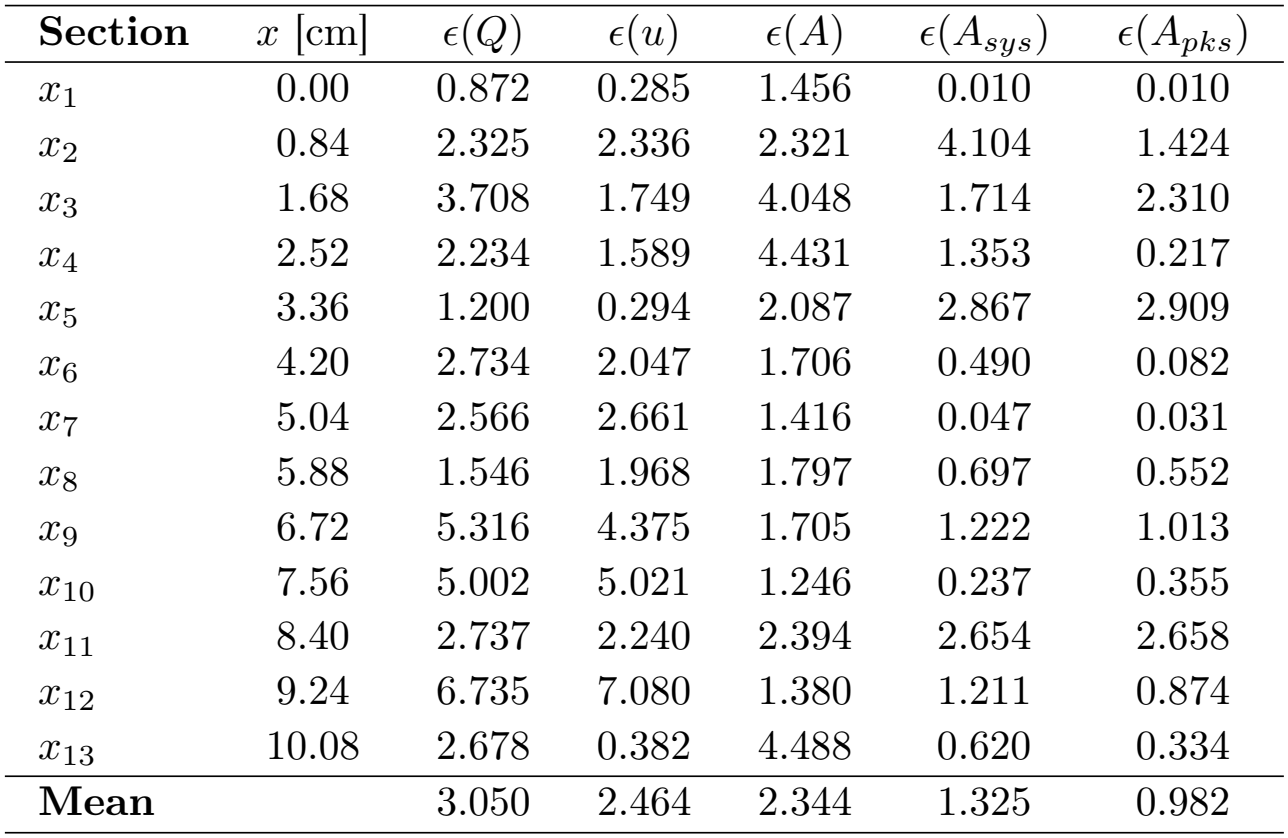
Test case C. Errors *ϵ* (%) between the PINN flow rate, velocity and lumen area reconstructions and the measured data at each section. *t*_*sys*_ = 0.336 s is the systolic time of section 1; 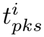 is the local peak-systolic time. Last row: average across sections.

### 3.4. Test case D: Common femoral vein – tube-law calibration and area reconstruction from reference venous haemodynamics

The fourth test case moves from arteries to veins. Venous walls are much more compliant than arterial walls, can collapse at low transmural pressure and are interrupted by valves, so the wall mechanics of the carotid cannot be reused. Since in-vivo venous area and pressure waveforms are rarely available together, we use as reference the haemodynamics of the lower-limb venous network computed by Cavallini and Coscia [10]. Their one-dimensional network was built from Echo-Doppler measurements of the left leg of a healthy 26-year-old male (Fig. 8 in [10]): the vessel diameters were measured on B-mode images and the inflow at the femoral vein was obtained from Doppler velocity recordings during calf squeezing, which reproduces the action of the muscular pump. The flow rate *Q*(*t*) and pressure *p*(*t*) waveforms computed with this network were digitised from Fig. 10 of [10]. The test case proceeds in three steps: (i) a venous tube law is calibrated with a PINN trained on the flow and pressure at one point of the common femoral vein and validated at a second point; (ii) a 1D forward solver [1] with the calibrated tube law is used to generate an in-silico reference dataset along the vein, since [10] reports no area; and (iii) this area is reconstructed from the flow and a single peak area value per section, using mass conservation only, as in the previous testcases.

*Data*. From the veins reported in [10], we use the two segments of the left common femoral vein (vessels 4 and 1 in their numbering), whose waveforms are available at the midpoint of each segment. In our one-dimensional domain of length *L* = 11.5 cm, these points lie at *x*_*v*4_ = 3.75 cm and *x*_*v*1_ = 9.50 cm, a distance of Δ*x* = 5.75 cm apart. The waveforms correspond to a single flow pulse, *t* ∈ [0.2, 1.2] s, resampled every 5 ms. In the healthy configuration the great saphenous vein carries negligible flow, so the junction is not modelled and the domain reduces to a single vein. The flow rate rises from about 2 to 84 ml/s and the pressure from about 0.2 to 11 mmHg at both points, and the wave at *x*_*v*1_ arrives later than at *x*_*v*4_, with the pressure peak delayed by about 40 ms. These two points are the only locations where reference data exist, so all the results below are shown in the segment between them: outside it, the PINN has neither data nor boundary conditions and its solution is an unconstrained extrapolation.

The wall mechanics now follow the tube law of Equation 3 with *m*_*σ*_ = 2, *n*_*σ*_ = − 3/2, *K*_*o*_ = 10.6 mmHg, *p*_*o*_ = 0 and an effective diameter *D* = 1.10 cm (*A*_*o*_ = 0.950 cm^2^), which give a reference PWV of *c*_*o*_ = 2.18 m/s (Equation 3). Since [10] reports no area waveforms, an in-silico reference dataset is generated with the 1D forward solver [1], using this tube law and driven by the reference waveforms of [10]. The solver is evaluated on a uniform grid of 47 sections, every 0.25 cm along the vein, providing *Q*(*x, t*) and *A*(*x, t*) at each section. This area is used as the ground truth of the reconstruction, and its maximum over the pulse provides the peak area value imposed at each section. As in Test case C, the PINN physics loss contains mass conservation (Equation 1) and its data are the flow waveform and a single area value, the peak area, at *N*_*s*_ sections. The main configuration uses only the two points where reference data exist:

- *N*_*s*_ = 2 (*x*_*v*4_ and *x*_*v*1_): the flow is the reference flow of [10] and the only area information is the peak area at each of the two points. This is the situation of a clinical examination with two ultrasound locations.

To assess how the reconstruction would improve if more measurement locations were available, three additional configurations use flow and peak area taken from the generated reference at further sections, since no reference data exist there:

- *N*_*s*_ = 3: one additional section at *x* = 5.75 cm, between the two points;
- *N*_*s*_ = 5: additional sections at *x* = 1.75, 5.75 and 9.75 cm;
- *N*_*s*_ = 47: every section of the grid.

The reconstruction is evaluated at the two data sections and at three sections in between (*x* = 5.00, 6.50 and 8.00 cm), which are data sections only for *N*_*s*_ = 47.

Figure 20 shows the result for *N*_*s*_ = 2. The flow is fitted at both points and correctly predicted at the sections in between. The reconstructed area reproduces the timing and the peak of the reference at all sections, including those without data, but its baseline level, before and after the pulse, is underestimated by about 0.07 cm^2^ (about 7%), and its downstroke is slightly steeper than in the reference. Mass conservation links the change of area in time to the gradient of the flow along the vein; with only two sections 5.75 cm apart, this gradient is not measured and the network must infer it from the difference between the two flow waveforms, which is small. The change of area over the pulse and its peak are therefore recovered, but the level away from the peak is only weakly constrained.

**Figure 20.**
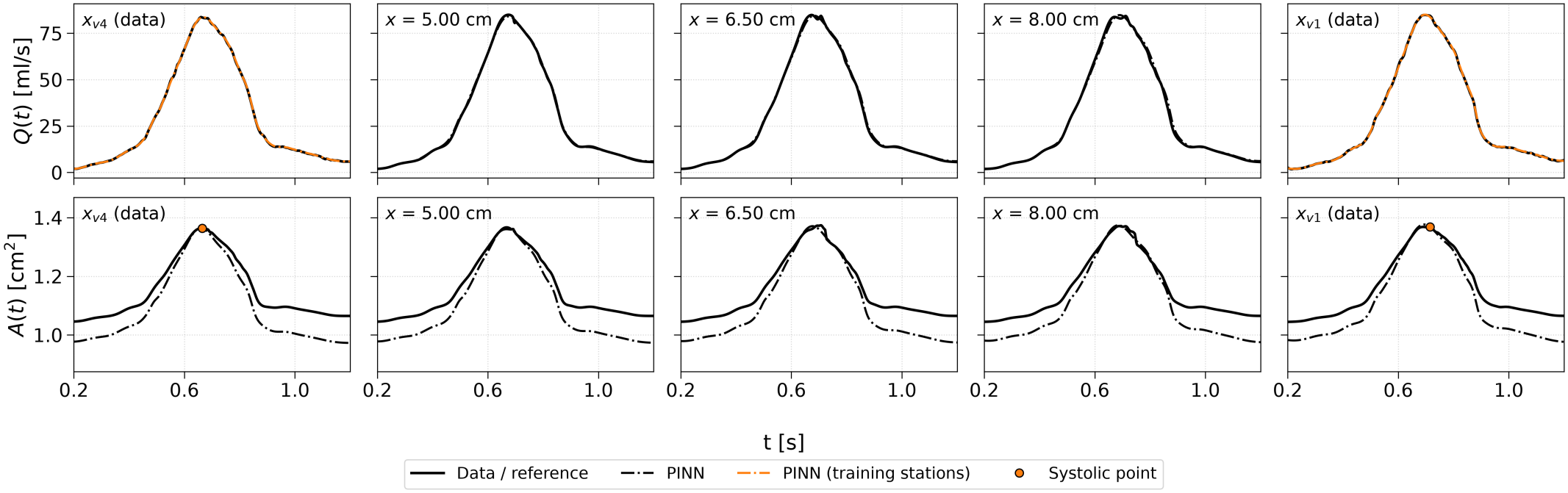
Test case D. Area reconstruction with mass conservation only, using data at the two reference points (*N*_*s*_ = 2). Top: flow rate; bottom: area. At sections *v*_1_ and *v*_4_ the PINN is trained on the available flow curve and exclusively on the peak area (dots); at the sections in between no data are used/available. Solid lines: reference.

Figure 21 shows the effect of adding sections. The overall error decreases with the number of sections, but not uniformly: with *N*_*s*_ = 3 and *N*_*s*_ = 5 the peak is overestimated at the sections without data (up to 1.43 versus 1.36 cm^2^ at *x* = 5.00 cm for *N*_*s*_ = 5), and the baseline level after the pulse drifts below the reference towards the proximal end, by up to 0.14 cm^2^ at *x*_*v*1_. With *N*_*s*_ = 47 the area is reproduced almost exactly in the distal half of the segment, but a smaller drift after the pulse remains at the proximal sections (*x* ≥ 8 cm). Since mass conservation only prescribes the time derivative of the area, small errors in the flow gradient accumulate after the peak, where the area is no longer anchored by the imposed value.

**Figure 21.**
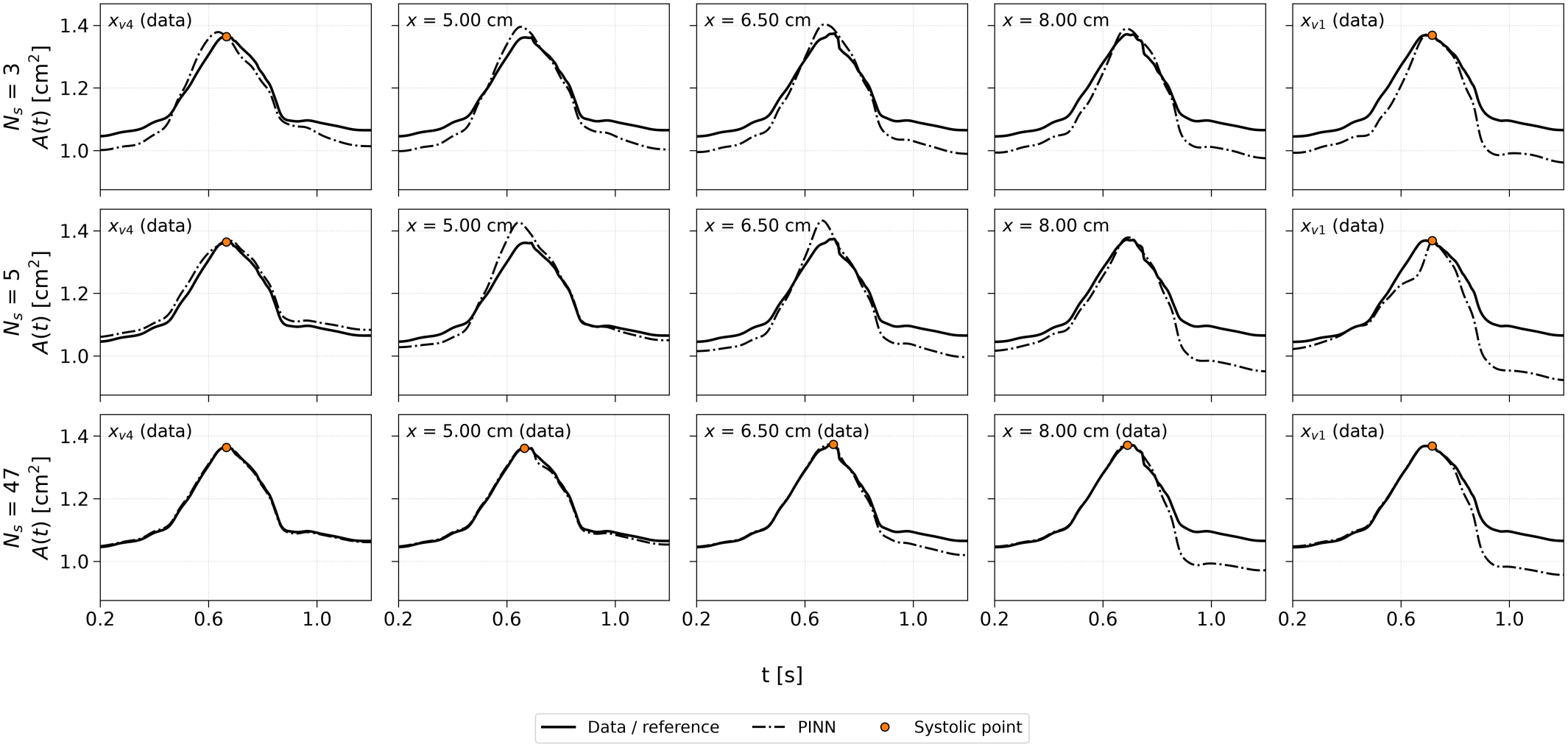
Test case D. Effect of the number of sections on the area reconstruction with mass conservation only, for *N*_*s*_ = 3 (top), *N*_*s*_ = 5 (middle) and *N*_*s*_ = 47 (bottom), at the same sections as in Fig. 20. Dots: imposed peak areas at the sections shown.

These results show that, in the vein, the peak area and the timing of the area waveform are recovered from the flow and the peak area at only two points, whereas the baseline level is underestimated by about 7%. Additional measurement locations reduce the error, although, unlike the 13 densely spaced stations of Test case C, the integration in time of small errors in the flow gradient makes the reconstruction drift after the pulse at the proximal sections.

Table 10 summarises the errors of Test case D. In the forward calibration runs, the flow rate at the predicted section is recovered with errors of about 2%, and the pressure with errors of about 5%, dominated by the time shift of the pressure downstroke discussed above rather than by its shape or amplitude. In the area reconstruction, the flow rate is recovered with errors below 1% in all cases. With only the two reference points (*N*_*s*_ = 2), the area error is 4.38%, mainly due to the underestimation of the baseline level, and it decreases as sections are added, to 3.66% with *N*_*s*_ = 3, 3.48% with *N*_*s*_ = 5 and 2.25% with *N*_*s*_ = 47.

**Table 10:** Test case D. Reconstruction errors *ϵ* (%), defined as in Appendix B, over the pulse (mass conservation only): PINN vs in-silico reference, averaged over 5 equally spaced sections between *x*_*v*4_ and *x*_*v*1_, fixed a priori.

| **Training sections** | *ϵ*(*Q*) | *ϵ*(*A*) |
|---|---|---|
| *N<sub>s</sub>* = 2 | 0.89 | 4.38 |
| *N<sub>s</sub>* = 3 | 0.70 | 3.66 |
| *N<sub>s</sub>* = 5 | 0.67 | 3.48 |
| *N<sub>s</sub>* = 47 | 0.26 | 2.25 |

## 4. Discussion

The results show that the time-resolved lumen area waveform can be reconstructed along arteries and veins from the velocity waveform and a single peak-systolic area value per section, using only mass conservation, without pressure data and without boundary conditions. The key element is that the velocity and the area along a vessel are not independent: they are linked by the conservation of mass, and the periodicity of the cardiac cycle closes the problem. As a result, the diastolic area, which is not used for training, is recovered in the arterial test cases, and in the vein the baseline area is recovered with a small underestimation; moreover, the method does not require any assumption on the wall stiffness or the tube law.

In the in-silico test cases, the reconstruction remains accurate in the presence of localised stiffening, aneurysmal dilations, noise and sparse sampling in time and space, with area errors below 4%. In the in-vivo cases, the PINN reproduces the area measured by MRI in the descending aorta and the area segmented from the B-mode images in the left common carotid artery, where, trained at only three sections, the mean error at the 13 sections is 2.3%. In the left common femoral vein, an in-silico dataset generated with a venous tube law calibrated against reference haemodynamics shows that the same mass-conservation approach also recovers the area waveform in a collapsible vessel, from only two measurement locations.

A regularising effect of the physics is also observed. With noise-free in-silico data, the reconstruction improves as more sections are used for training, whereas with in-vivo data a few sections are enough and adding more does not necessarily improve the result, since each section brings its own noise and acquisition errors; with few sections, the PINN fills the domain with the solution that best satisfies mass conservation, which filters the measurement noise.

This is what makes the framework useful in practice. Since the reconstructed area is, by construction, consistent with mass conservation and the measured flow, its comparison with the area segmented by the device provides a physics-based check of the measurement. Agreement within a few percent supports the segmented signal, while larger localised deviations identify the sections whose area, velocity or synchronisation should be reviewed, for example due to a misaligned insonation angle, the compression of the vessel by the probe, out-of-plane motion or segmentation errors. The method can therefore be used as a quality-control step for MRI and Echo-Doppler data before they are used to estimate vascular parameters or as input to patient-specific models.

### 4.1. Limitations and future work

This study has some limitations. The in-vivo data correspond to single healthy subjects, and the method should be assessed in larger cohorts and in pathological vessels. The area is used only at peak systole, so the accuracy of the reconstruction depends on the correct identification of this instant at each section; when only a length-averaged systolic time is available, timing errors between sections propagate to the reconstruction. In the venous case, the data are in-silico, generated with a tube law calibrated against the 1D venous network of [10]; in-vivo validation with segmented venous areas is therefore still required. Future work will extend the framework to the inference of the wall stiffness and viscoelasticity from the reconstructed area and the measured pressure, to venous pathologies such as deep vein thrombosis, and to its validation with in-vitro experiments in a mock circulatory loop with known ground truth.

## 5. Conclusions

This work has shown that one-dimensional Physics-Informed Neural Networks can reconstruct the time-resolved lumen area waveform of arteries and veins from the measured velocity and a single peak-systolic area value per section, using mass conservation only and without pressure data or boundary conditions. The method was validated in-silico in a thoracic aorta with localised stiffening, aneurysms, noise and sparse sampling, with area errors below 4%, and was successfully applied to in-vivo MRI data of the descending aorta and Echo-Doppler data of the common carotid artery, where it reproduced the segmented area at unseen sections with a mean error of 2.3%. In an in-silico dataset of the common femoral vein, generated with a calibrated venous tube law, the area was reconstructed from only two measurement locations with a mean error of 4.4%, decreasing to 2.3% when 47 sections were used. Because the reconstructed area is consistent with the conservation of mass and the measured flow by construction, its comparison with the segmented area provides a physics-based check of the physical consistency of MRI and Echo-Doppler data. The method can thus serve as a pre-processing step in clinical haemodynamic pipelines, identifying and correcting inconsistent area measurements before they are used downstream.

## CRediT authorship contribution statement

**Javier Orera:** Conceptualization, Methodology, Software, Formal analysis, Investigation, Visualization, Writing – original draft. **Yago Estévez:** Software, Data curation, Writing – review & editing. **Luis Sánchez-Fuster:** Doppler measurements, Data curation, Review & editing. **Jordi Alastruey:** Data curation, Writing – review & editing. **Esteban Calvo:** Supervision, Writing – review & editing. **Abraham Prieto:** Conceptualization, Funding acquisition, Writing – review & editing. **Javier Murillo:** Conceptualization, Supervision, Funding acquisition, Writing – review & editing.

## Data and code availability

The code and data supporting the findings of this study will be made openly available upon publication.

## Declaration of generative AI and AI-assisted technologies in the writing process

During the preparation of this work the authors used AI-assisted technologies to improve the language and readability of the manuscript. The authors reviewed and edited the content as needed and take full responsibility for the content of the publication.

## Acknowledgements

This work was supported by project PID2023-150074NB-I00 funded by MICIU/AEI/10.13039/501100011033 and by FEDER, UE. The authors would like to thank Huong Nguyen, from the University of California, Santa Barbara, for her valuable contribution to the conceptualisation of Test case D.

## Appendix A. Forward solver results for a healthy young adult

In order to show the parameters involved in the 1D cardiovascular simulator, we run a 1D Finite-Volume (FV) forward solver [1] and compare the in-silico predictions with the available in-vivo patient’s data.

The set of input parameters required for the forward computation using the 1D-FV solver includes: the diastolic geometry of the vessel, specifically length *L* and the diastolic lumen area *A*_*o*_ at each location *i* along vessel *v*, evaluated at the diastolic time 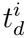. The set of necessary input parameters also includes the value of the *c*_*o*_ along the vessel. This value is usually taken constant for each vessel.

External boundary conditions are modelled as 0D-lumped parameters models, and they are called Windkessel models. These models emulate the behavior of arterioles or capillaries, but unlike distributed models, they are treated as time-invariant and exclude inertance. The most widely used configuration incorporates a reflection coefficient, a resistive element, and a compliant element. These parameters can be calibrated by the 1D-FV solver, but can also be set to a specific value if they are known. In this scenario, they are set to the values provided in [3].

Figure *A*.22 shows the 26 segments into which the thoracic aortic network was divided. Details of the geometry (lumen radii of the segments, length of the segments and PWV at each segment) can be found in Table 1 of [3].

**Figure A.22.**
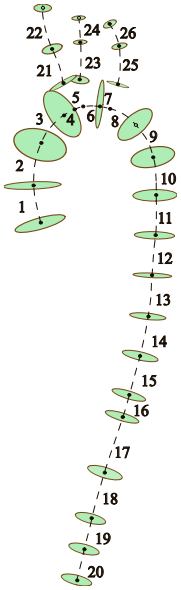
Test case A. Thoracic aortic segmentation used for the 1D-FV solver.

Figure A.23 shows the prediction of the forward 1D-FV solver at different locations along the thoracic aortic network. The 1D-FV solver is a Roe-type solver. Details of the employed numerical method can be found in [16].

1D-FV solver predictions are in agreement with in-vivo measurements. Error metrics are defined in Appendix B. The error for the flow rate *e*_*Q*_ lies below 10% while the error for the pressure prediction *e*_*p*_ at the LCCA (*v*_24_) is below 15%.

**Figure A.23.**
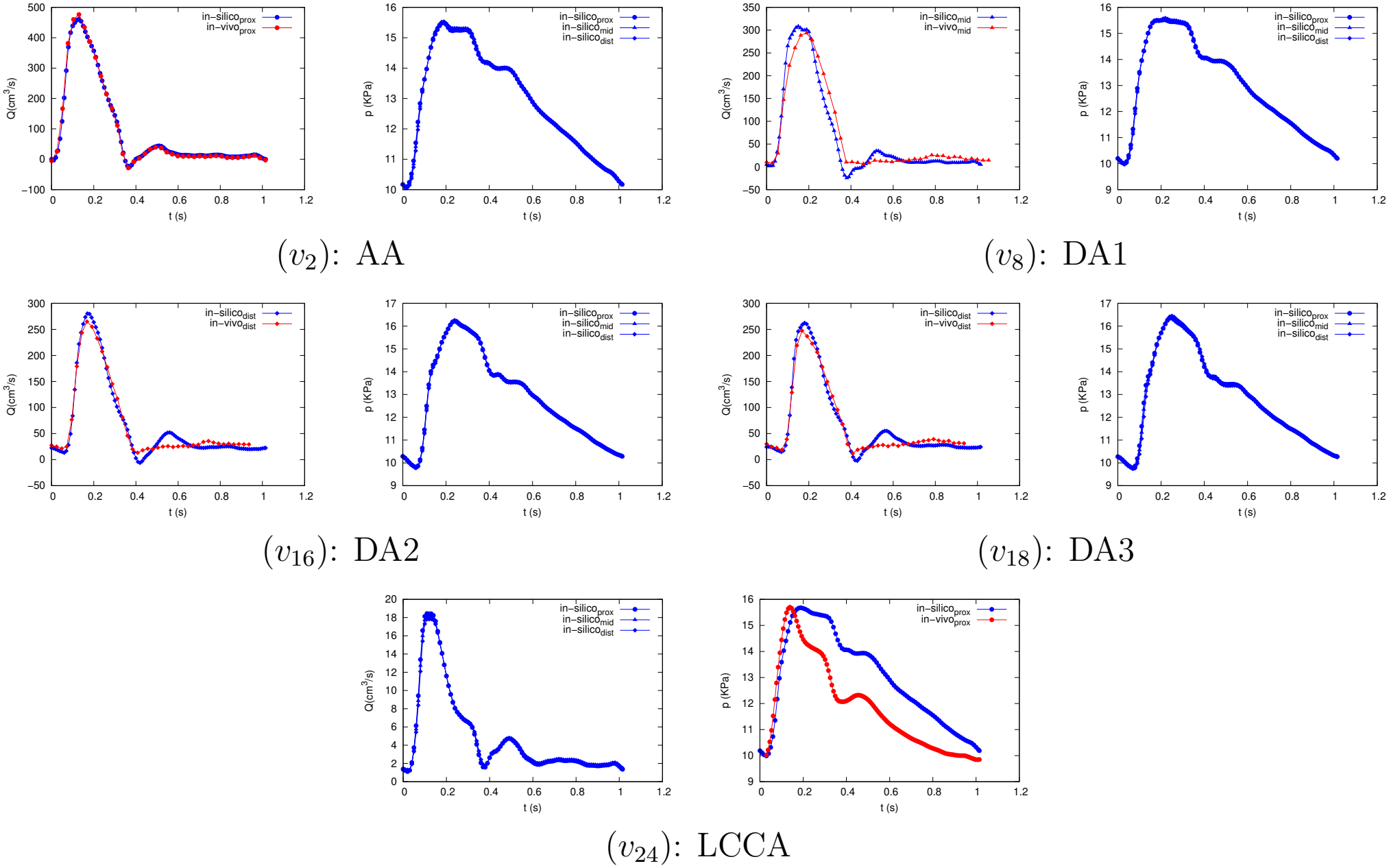
Test case A. 1D-FV solver predictions vs. MRI and tonometry measurements performed in [3] for several arteries of the thoracic aortic network. In-vivo pressure measurements are only available in *v*_24_ (LCCA).

## Appendix B. Error metrics

All errors are given in percent. For a predicted lumen cross-sectional area signal *A*_*i*_(*t*) and the *ground truth* reference signal *Ã*_*i*_(*t*) at section *i*, the error is defined as the root mean square difference over the cardiac cycle, normalised by the maximum reference value at that section (to avoid division by values close to zero), and averaged across the *S* spatial sections where reference data are available:

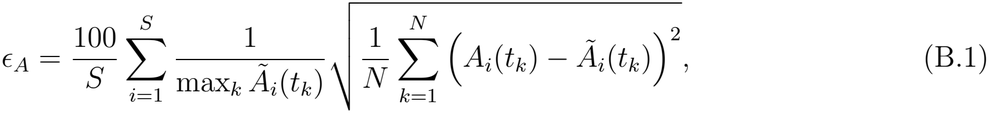

where *N* is the number of temporal samples in the cardiac cycle (or in the flow pulse, for the vein) and *S* the number of sections. The errors of the flow rate, the velocity and the pressure are defined in the same way:

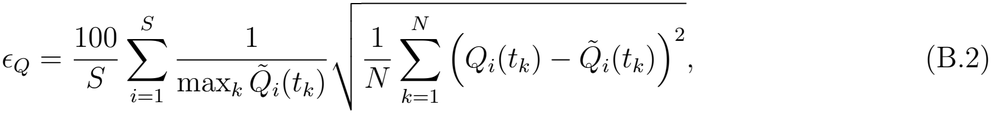

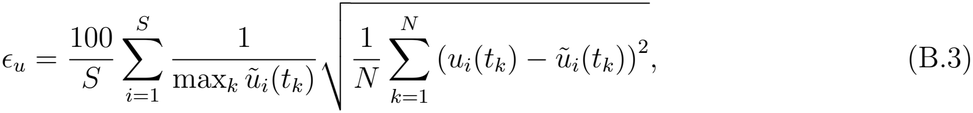

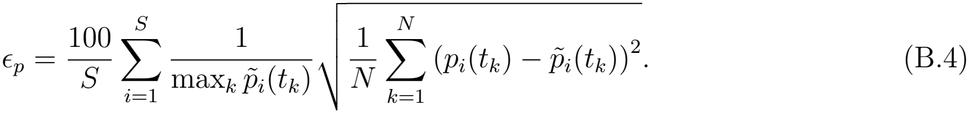

When only systolic area measurements are available, at a single global systolic time *t*_*sys*_ (dataset 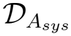), the systolic area error compares the prediction with the training data at the *n*_*A*_ sections:

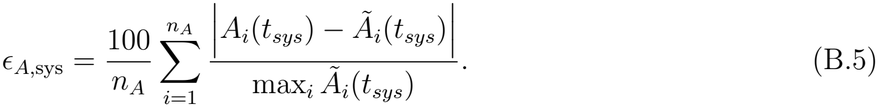

Similarly, when the peak-systolic times are available locally for each section, the dataset

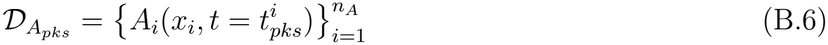

defines the peak-systolic area error

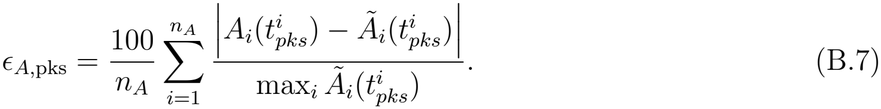

In all cases, if the predicted signal is defined on a temporal grid different from that of the reference, it is evaluated at the reference time instants by interpolation before computing the errors.

